# Microbial antagonism constrains the evolution of antibiotic resistance but amplifies the advantage of resistant mutants

**DOI:** 10.64898/2026.12.18.775239

**Authors:** Adriana Espinosa-Cantú, Astin Krause, Gabriela Petrungaro, Timon Wittenstein, Jan Großbach, Tobias Bollenbach

## Abstract

Antibiotic resistance typically emerges within microbial communities, yet the rules of its evolution come almost entirely from bacteria grown alone. Here we show that microbial antagonism acts on resistance in two opposing directions, limiting how far it evolves and amplifying the advantage of each mutant that arises. To separate them, we built an evolution platform that tracks a focal population by bioluminescence and tunes each culture’s dose to hold that population at the same size while it coexists with a partner. We evolved an *Escherichia coli* strain alone and with each of 69 urinary tract infection isolates. Antagonistic partners constrained resistance evolution, almost completely under nitrofurantoin, partially under ciprofloxacin. Yet the more strongly a partner suppressed the ancestor, the greater the mutant’s advantage. Most *Pseudomonas* isolates broke this pattern, giving mutants no advantage. Alongside *Pseudomonas lurida*, a hundred-fold more independent populations still failed to evolve resistance, whereas connecting them by migration succeeded, so the partner blocks spread, not emergence. Sequencing found the same canonical resistance genes in both contexts but different alleles, including a clinically common *gyrA* variant absent from monoculture. Whether resistance evolves, and which allele prevails, therefore depends as much on the neighborhood as on the drug.

## Introduction

Antibiotic resistance mostly evolves within dense multispecies communities, especially in polymicrobial infections treated in the clinic. It is usually studied as if bacteria lived alone. Neighboring strains are not a passive backdrop. Interactions between coexisting populations shape community dynamics and treatment outcomes^1–6^. They set how large a population grows, how much drug reaches it, how strongly a resistance mutation is favored once it appears, and whether it then spreads. These effects need not pull in the same direction. A neighbor that suppresses a population removes the very cells in which resistance mutations would arise. That same suppression could make any mutant that does arise more advantageous. Which of these effects wins may decide whether a strain becomes resistant at all, and which allele it fixes.

Community context changes the pace and the outcome of resistance evolution. Microbial interactions can favor sensitive strains, reducing the fraction of resistant populations^7,8^, and determining which resistant lineages prevail^9^. Ecological interactions can slow^10,11^, enable^12,13^ or accelerate^14–16^ resistance evolution, select among alternative resistance variants^17^ and drive the evolution of tolerance^18^. Communities influence the emergence and spread of antibiotic resistance by affecting population size, mutation rate, active metabolism, antibiotic susceptibility, antibiotic efficacy and mutant fitness^19–24^. Recent studies have extended these comparisons to many strain combinations^25,26^. However, a quantitative framework for evolution experiments in mixed cultures^27^ that holds the focal population at a defined size^28–30^ is still missing. Without such control, a partner that simply shrinks its neighbor’s population is indistinguishable from one that changes the selection acting on it.

Polymicrobial urinary tract infections (UTIs), in which more than one pathogenic strain coexists in high abundance (i.e., CFU ≥ 10^5^/mL)^31–33^, are an excellent starting point for such a framework^25,26^. They are a major public-health burden and common in catheter-associated infections and in immunocompromised or elderly individuals^32,34^. A typical polymicrobial UTI comprises two to five organisms^31^, few enough to map exhaustively, yet sufficient for community-level effects to emerge, with *Escherichia*D*coli* as the most frequent pathogen^33,35–37^. Interactions among UTI isolates modulate antibiotic response, disease development and resistance evolution^15,31–33,38^. Molecules released by one strain can blunt an antibiotic’s effect on another without a single mutation. Resistance in such a community thus begins from a baseline that monoculture cannot reproduce.

Here, we evolved a focal *E. coli* strain, *Elux*, in monoculture and in co-culture with 69 polymicrobial UTI isolates under two clinically relevant antibiotics, nitrofurantoin and ciprofloxacin. A chromosomal luciferase reported the focal population size in real time, and we used that signal to tune the drug dose of each culture individually, holding that population at the same size while it coexisted with its partner. We then measured the relative fitness of nitrofurantoin-resistant mutants against the same panel. We ran a second evolution experiment with *Pseudomonas lurida*, enlarging and then connecting the focal populations to test whether population size is what limits resistance evolution. Whole-genome sequencing showed where genetic routes to resistance in co-culture diverged from those in monoculture. Together, these experiments separate a partner’s effect on the supply of resistance mutations from its effect on the advantage that lets those mutants spread, and show that the neighborhood sets which allele prevails.

## Results

### Feedback control on the focal strain sustains selection while preserving coexistence

We evolved a focal strain alone or together with one or more partner strains (Fig. 1, Fig. S1). The focal strain, *Elux*, is an *E. coli* laboratory strain carrying a chromosomally integrated *luxCDABE* operon, so that its abundance can be read out in real time as light. The partners were 69 polymicrobial UTI isolates spanning diverse genera^31,38^ (Fig. S1A, Table S1). Populations were evolved as monocultures, pairs or quartets (Fig. 1A,B, Fig. S1B), with no drug or with nitrofurantoin or ciprofloxacin, two antibiotics commonly used to treat UTIs^39,40^. The two act by different mechanisms and resistance to each arises through different mutations. Nitrofurantoin is a prodrug activated inside the cell, so losing either activating nitroreductase, NfsA or NfsB, confers resistance^41^. Ciprofloxacin poisons DNA gyrase, and point mutations in *gyrA* confer resistance^42,43^. Neither the antibiotics nor the culture conditions affected *Elux* bioluminescence, supporting its use as a proxy for *Elux* population size^25^. We automated serial transfers every 24 h while continuously monitoring population size, which let us adjust the dose at every transfer and hold the focal population at a set point (Fig. 1B). Altogether, this design yielded 323 independently evolving populations per drug, enough to address which ecological interactions accelerate, impede or reroute resistance evolution.

**Figure 1.**
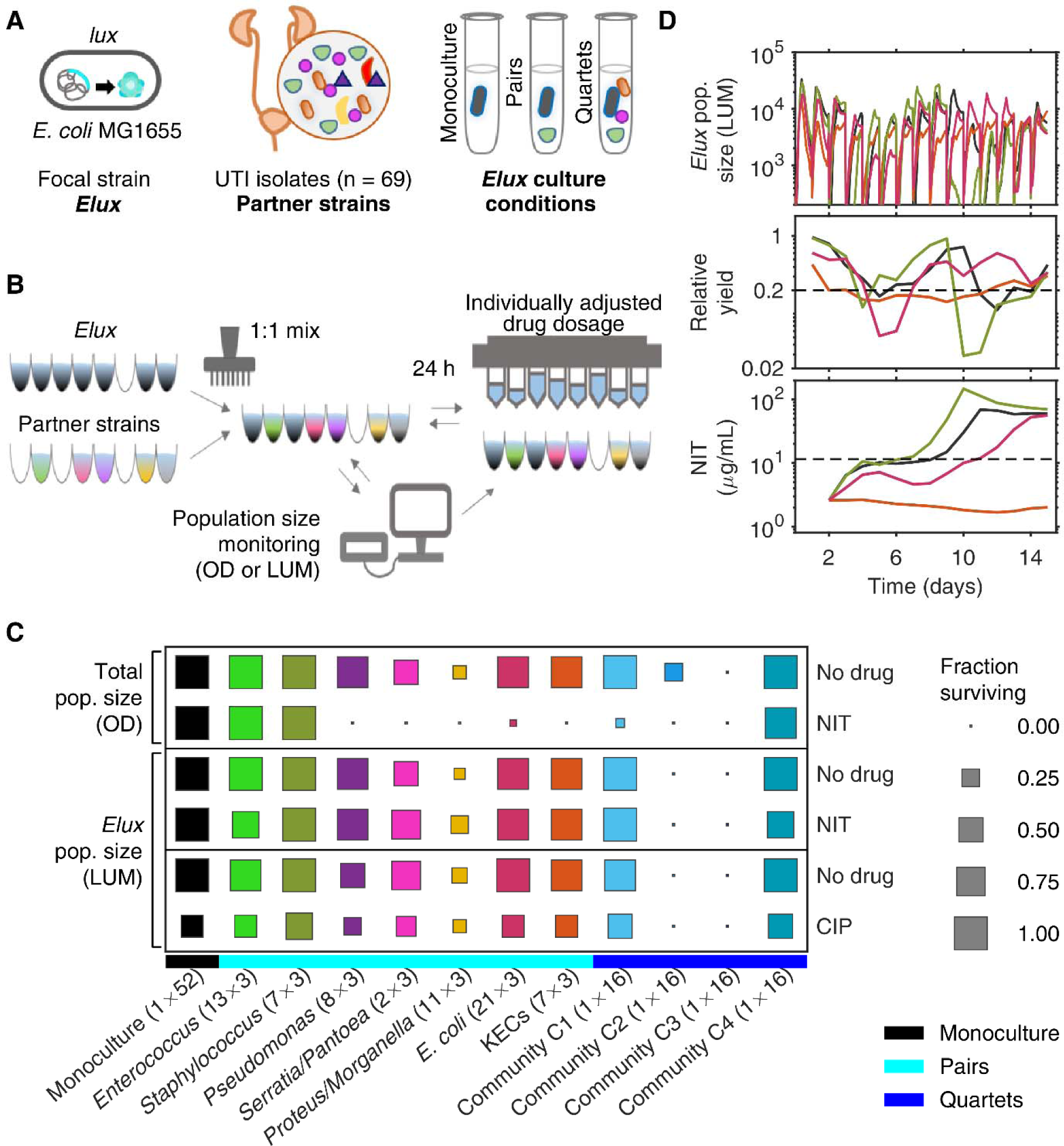
Feedback control on bioluminescence, rather than on total population size, keeps the focal strain alive under selection in co-culture. A) The focal strain *Elux*, an *E. coli* MG1655 carrying a chromosomal *lux* cassette, was evolved alone or with partner strains drawn from 69 urinary tract infection (UTI) isolates, as pairs or quartets. B) Experimental scheme. *Elux* (black) and partner strains (colors) were mixed 1:1 and transferred every 24 h, with population size monitored continuously and the drug dose set for each culture individually, either from the total population size (optical density, OD) or from the *Elux* population alone (luminescence, LUM). **C)** Fraction of *Elux* cultures still alive at the last transfer, shown by square size. Top block, OD-feedback control; lower two blocks, LUM-feedback control. Rows give the drug condition (no drug; NIT, nitrofurantoin; CIP, ciprofloxacin). Columns give the culture condition, grouped as monoculture (black bar), pairs (cyan) and quartets (blue) and labeled by partner genus or community identifier, with the number of distinct strains or combinations and replicates as (*n* × r). KECs, *Klebsiella* spp., *Enterobacter cloacae* and *Citrobacter koseri*; Fig. S1 gives the full grouping and community composition. **D)** Representative time courses under LUM-feedback control with nitrofurantoin: *Elux* alone (black) or paired with *Staphylococcus simulans* (olive), *Klebsiella pneumoniae* (orange), or *E. coli* (pink). Top, *Elux* population size (LUM). Middle, yield per transfer relative to day-1 drug-free monocultures; after each cycle the dose is adjusted to hold this at the target value of 0.2 (dashed line). Bottom, the resulting nitrofurantoin concentration for each culture (dashed line, ancestral MIC).

Whether the focal strain survived at all depended on which population the feedback control monitored. In a first 15-day experiment, we set the nitrofurantoin dose from the total population size (OD_600_; Fig. S2, Methods “OD-feedback control”). *Elux* frequently went extinct in co-culture (Fig. 1C, Fig. S2B). Because *Elux* is more drug-sensitive than most of its partners (Fig. S1C), a dose that holds the community at its target is lethal to the focal strain (Fig. S2C,D), and the antibiotic turns the co-culture into a monoculture of the partner.

We therefore let the focal strain set its own dose. Bioluminescence reports the *Elux* population size at every transfer, and the protocol adjusts the antibiotic concentration to hold that population at a target yield (Fig. 1D, Fig. S3, Methods “LUM-feedback control”). Because the protocol sets the concentration from the yield of the focal strain alone (Fig. S3A,B), the partner’s effect on *Elux* yield shifts the expected dose in the absence of evolution (Fig. S3C); we return to this baseline below. Over 15 days with nitrofurantoin and 13 with ciprofloxacin (∼45 and ∼40 generations), this closed loop held median *Elux* populations at ∼10a–10a CFU/mL. *Elux* persisted alongside its partner far more often than under OD feedback (Fig. 1C, Fig. S4). Sustaining selection on the focal strain itself therefore makes resistance evolution in a polymicrobial community experimentally accessible.

The antibiotics did not only harm the sensitive strain; in a few pairs they stabilized it. Populations containing *Proteus* lost *Elux* more often than expected by chance under every antibiotic condition (Table S2). Yet in a subset of the *Proteus* pairs (4 of 10 with nitrofurantoin, 2 of 10 with ciprofloxacin), *Elux* was more stable with the antibiotic than without it. *Elux* is the more sensitive strain in each of these pairs (Fig. S1C), so the antibiotic cannot be handing it a direct competitive advantage. This rescue of a sensitive strain by the very drug that kills it is a first sign that ecological context can reverse the effect of an antibiotic.

### Antagonistic partners limit the extent of resistance evolution

The culture context determined how far resistance evolved (Fig. 2). We measured resistance as *C*_max_, a robust estimate of the highest dose a population sustained (Methods). *C*_max_ tracks the MIC proxy measured from colonies isolated at the end (Fig. 2A,B). We called a population resistant when *C*_max_ exceeded twice the ancestral *Elux* (*Elux*_anc_) MIC. In monoculture, resistance evolution was the rule, arising in 42 of 52 populations under nitrofurantoin (up to nine-fold the ancestral MIC) and 41 of 52 under ciprofloxacin (up to 25-fold; Fig. 2C). In co-culture it was the exception, and the two drugs parted ways. Nitrofurantoin resistance arose in only 47 of 271 co-cultures, almost all of them pairs with *Enterococcus* or *Staphylococcus* isolates and one quartet (community C4; Fig. 2C). Ciprofloxacin resistance arose in 96 of 271 and was spread across partner groups (Fig. 2C). Nitrofurantoin resistance was thus nearly abolished in co-culture, whereas ciprofloxacin resistance was only reduced.

**Figure 2.**
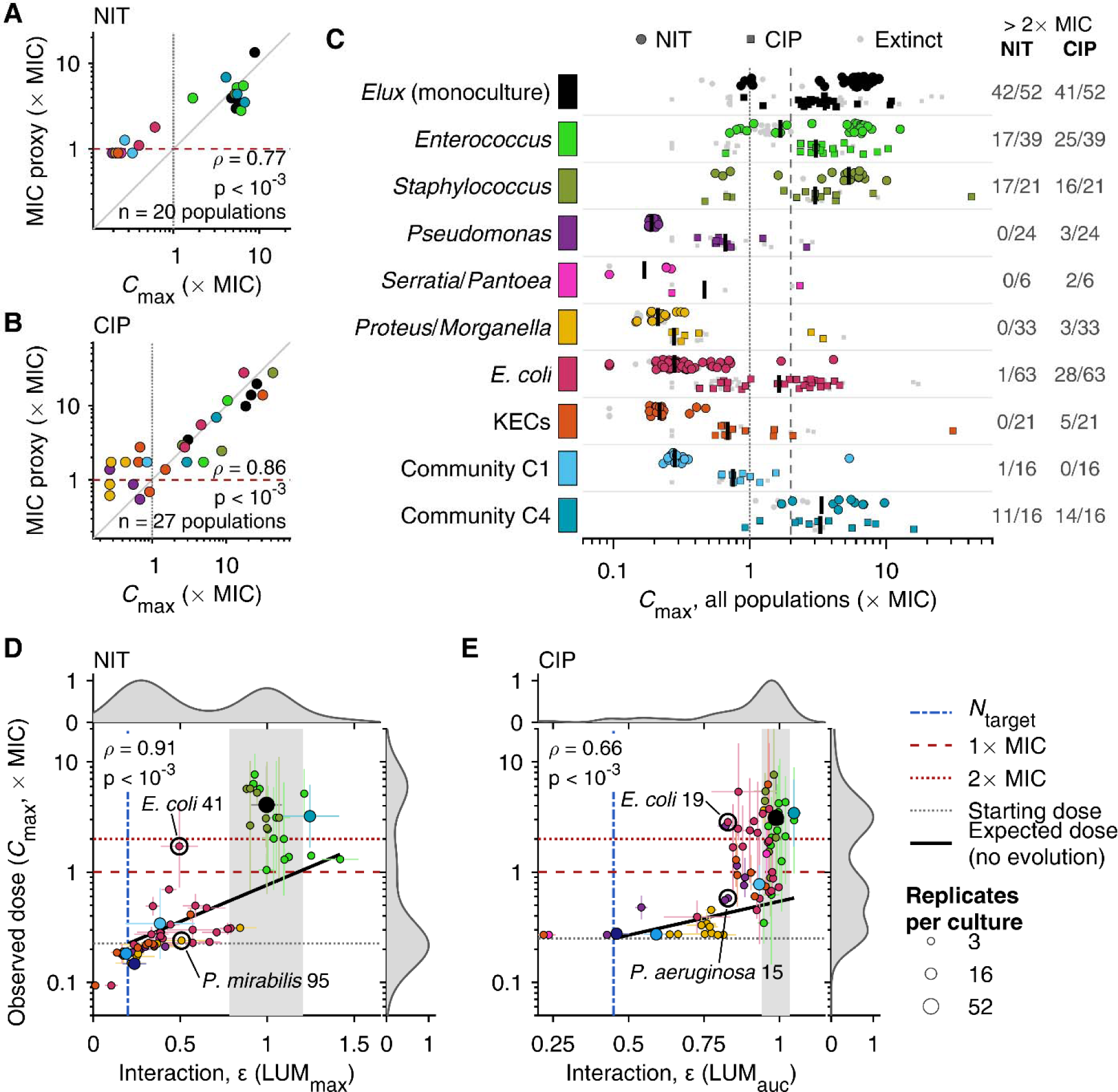
Partner antagonism constrains resistance evolution, more severely under nitrofurantoin. All data from LUM-feedback control. **A, B)** Resistance of isolated colonies (MIC proxy) against the mean of the three highest drug concentrations a population sustained (*C*_max_), under nitrofurantoin (NIT, A) and ciprofloxacin (CIP, B), both as multiples of the ancestral *Elux* MIC. The MIC proxy is the geometric mean over colonies from one population (NIT, 31 colonies from 20 wells; CIP, 82 from 27 wells). Gray line, identity; dotted lines, 1× MIC; colors give the culture of origin (key in C). ρ is the Spearman correlation, here and in D and E. **C)** *C*_max_ of every well, by culture. Circles, NIT; squares, CIP; light gray, extinct populations; black bars, medians. Dotted and dashed lines mark 1× and 2× MIC, the resistance threshold. Fractions at the right give the wells exceeding 2× MIC for each drug, extinct wells included. Communities C2 and C3 are omitted because most of their populations went extinct. **D, E)** Observed dose against the ecological interaction ε, the partner’s effect on *Elux* abundance (Methods), under NIT (D) and CIP (E). Each marker is one culture at its mean ε and geometric mean *C*_max_; marker size gives the number of replicate wells, whiskers ±1 SD of ε (horizontal) and the geometric SD of *C*_max_ (vertical). ε is computed from the readout each protocol uses: maximum luminescence (LUM_max_) for NIT, area under the luminescence curve (LUM_auc_) for CIP. The gray band (mean ± 2 SD of the *Elux* monoculture controls; 0.782–1.207 in D, 0.941–1.035 in E) marks neutral interactions, with antagonistic cultures to its left and facilitative ones to its right. The expected-dose line is the concentration at which each feedback control would settle given ε and no evolution (Fig. S3); the dash-dot line is the set point *N*_target_, below which the target yield cannot be reached at any dose (10 of 74 cultures under NIT, 3 of 74 under CIP). The horizontal lines mark 1× MIC (dashed), 2× MIC (dotted) and the starting dose (gray dotted). Circled markers highlight pairs with near-identical ε but contrasting outcomes. Marginal curves are kernel densities over all cultures (*n* = 74 each).

Where nitrofurantoin resistance did arise, it came at the partner’s expense. Once *Elux* became resistant, its *Enterococcus* and *Staphylococcus* partners were largely excluded (Fig. S5). The same partners persisted without drug and under ciprofloxacin, where plating on chromogenic agar showed focal and partner strains coexisting throughout (Fig. S4, Methods). Their loss under nitrofurantoin may also reflect their own limited capacity to evolve resistance to it. Consequently, antibiotics can end coexistence from either side, by removing the focal strain or by letting it take over.

The simplest explanation for the difference between monoculture and co-culture is the partner’s effect on the number of cells available to mutate. We quantified the ecological interaction, ε, as the effect of a partner strain on *Elux* yield at the start of the experiment in the absence of drug (Fig. S6, Methods). Partners were classified as antagonistic when they suppressed yield, whether by resource competition or direct interference^44,45^, facilitative when they raised it and neutral otherwise (Fig. S6A). A facilitative partner enlarges the focal population and with it the mutation supply, whereas an antagonistic one shrinks both. Interactions were reproducible and consistent with the phylogeny of the partner. Gram-positive partners (*Enterococcus*, *Staphylococcus*) were mostly neutral, and Gram-negative partners were mostly antagonistic (Fig. S6B–D).

The expectation that antagonistic partners restrict resistance held under nitrofurantoin and only partly under ciprofloxacin. Nitrofurantoin resistance arose almost exclusively with neutral or facilitative partners; with antagonistic ones, it was delayed and weakened (Fig. 2D). Only two co-cultures with antagonistic partners, both pairs with *E. coli* isolate 41, surpassed the ancestral *Elux* MIC (Fig. 2D), and only one of these met our definition of resistance. Under ciprofloxacin, resistance evolved with antagonistic, neutral and facilitative partners alike (Fig. 2E). The outcomes of quartets largely mirrored those of the pairs containing their most antagonistic member (Fig. S7), as expected when the strongest competitor dominates multispecies interactions^46^. The exception was community C4, which increased *Elux* yield more than any single partner and in which resistance arose slightly earlier than in monoculture (Fig. 2C,D, Fig. S7). This was the only context in which neighbors sped resistance up rather than slowing it down.

Antagonism of equal strength, however, did not produce equal outcomes. Under nitrofurantoin, *Elux* surpassed the ancestral MIC in co-culture with *E. coli* isolate 41, whereas with the comparably antagonistic *P. mirabilis* isolate 95 it reached only 0.24 × MIC (Fig. 2D). Under ciprofloxacin, *Elux* evolved resistance with *E. coli* isolate 19 but not with *Pseudomonas aeruginosa* isolate 15, despite an almost identical strength of antagonism (Fig. 2E). Hence, the identity of the partner mattered beyond how strongly it suppressed the focal strain.

### A few partner traits predict how far resistance evolves

Differences between equally antagonistic partners should trace back to measurable traits of the partner strain. In the absence of evolution, the concentrations the protocols deliver depend on the partner’s ecological interaction (Fig. S3C). We therefore quantified the extent of evolution, Δ*C*, as the departure of the highest dose a population sustained (*C*_max_) from the expected dose (*C*\*, Methods). For each partner strain, we related Δ*C* to its yield in monoculture (*K*_u_), its own resistance to the drug (*R*_u_) and its effect on *Elux* growth rate (*E*_g_; Fig. 3A). We also asked whether Δ*C* depended on the number of generations *Elux* completed (*G*). Partner yield and the partner’s effect on growth rate each correlated with Δ*C* on their own, but neither correlation survived once we controlled for the ecological interaction, ε (Fig. 3A). Both correlations therefore reflected collinearity with ε. The number of generations correlated positively with the extent of evolution and stayed significant after controlling for ε (Fig. 3A), as expected for an outcome of the experiment. In principle, a resistant partner could shield the focal strain and give it time to evolve, or simply outgrow it. In the partial correlations, *R*_u_ significantly explained the extent of evolution under both antibiotics: the less resistant the partner, the further *Elux* ran past its expected dose (Fig. 3A,B). Under ciprofloxacin the association was weak in the raw correlation (ρ = −0.15, p = 0.23) and emerged only after controlling for ε (ρ = −0.57, p < 10^−3^; Fig. 3B). Controlling for the partner’s phylogenetic group (*T*) as well left the ciprofloxacin correlation intact (ρ = −0.46, p < 10^−3^) but removed the nitrofurantoin one (ρ = −0.21, p = 0.22; Fig. 3A). Under nitrofurantoin the effect of partner resistance therefore follows the phylogenetic group, whereas under ciprofloxacin it follows resistance acquired at the strain level. Of the traits we measured, only the partner’s own resistance mattered beyond the ecological interaction.

**Figure 3.**
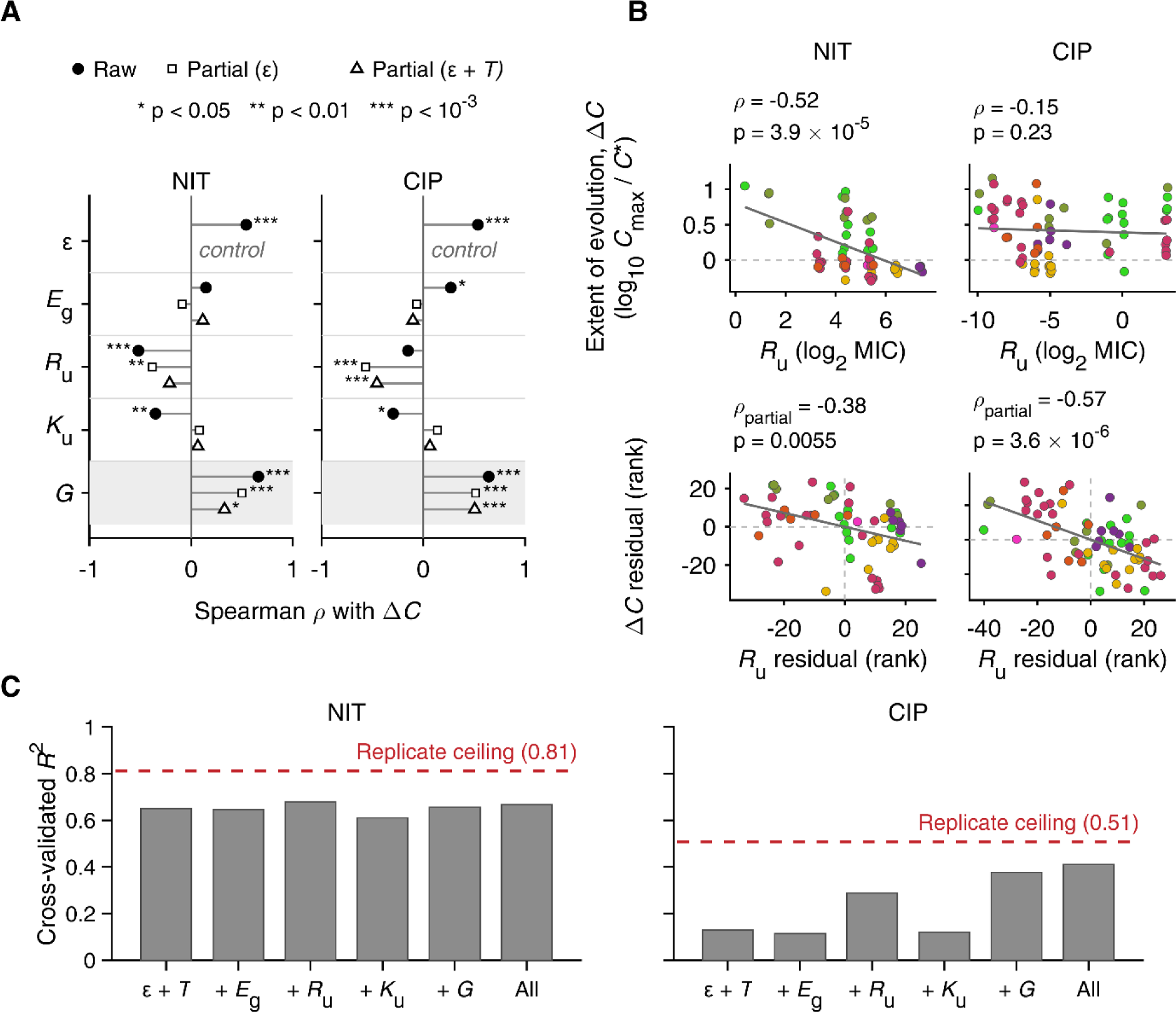
Less resistant partners let the focal strain evolve further, once the ecological interaction is accounted for. **A)** Spearman correlation of each partner factor with the extent of evolution, Δ*C* = log₁₀(*C*_max_/*C*\*), under nitrofurantoin (NIT, left; n = 60 partner strains) and ciprofloxacin (CIP, right; n = 66). Filled circles, raw correlations; open squares, partial correlations controlling for the ecological interaction ε; open triangles, partial correlations controlling for ε and the partner’s phylogenetic group (*T*); ε itself is marked as the control. *E*_g_, effect of the partner on *Elux* growth rate; *R*_u_, the partner’s own resistance (log₂ MIC proxy); *K*_u_, partner yield (log₂ OD); *G*, generations completed, shaded because it is an outcome of the experiment rather than a property of the partner. Asterisks give Benjamini–Hochberg corrected p: * p < 0.05, ** p < 0.01, *** p < 10⁻³. **B)** Extent of evolution against the partner’s own resistance, under NIT (left) and CIP (right). Top, raw values (x-jittered); bottom, the rank residuals of Δ*C* and *R*_u_ after both are regressed on the ranks of ε. Each point is one partner strain, colored by partner group as in Fig. 1. **C)** Leave-one-strain-out cross-validated *R*² of linear models of Δ*C*. NIT, left; CIP, right. Every model includes the ecological interaction and the phylogenetic group of the partner strain; bars add one factor at a time to that base, and “All” includes all four. The dashed line shows the replicate ceiling for that drug (0.81 for NIT, 0.51 for CIP).

To weigh these factors against each other, we predicted the extent of resistance evolution with cross-validated linear models. Each model contained the ecological interaction and the partner’s phylogenetic group (ε + *T*), either alone, with one further factor, or with all four (Fig. 3C, Methods). The two antibiotics behaved differently. For nitrofurantoin, this base already explained 65.0% of the variance; adding the partner’s own resistance barely improved on this (67.8%), and the full model reached 66.7% (Fig. 3C). For ciprofloxacin, the same base explained only 13.0%, and partner traits improved the prediction: the partner’s resistance raised it to 28.9%, generations to 37.7%, and all four factors together to 41.0% (Fig. 3C). In both cases the models came close to what the experiment allowed: replicate populations of the same partner strain agreed only a little better (*R*² = 0.51 for ciprofloxacin, 0.81 for nitrofurantoin; Fig. 3C). Dropping the phylogenetic group from the base reproduced the pattern seen in the partial correlations (Fig. 3A,B), with the partner’s own resistance improving the prediction under both drugs (Fig. S8). A few measured properties of the partner therefore predict how far resistance evolves, almost as closely as the experiment itself can be repeated.

### Partners that suppress the ancestor amplify the advantage of resistant mutants

Having shown that partners change *Elux* population size, we asked whether they also change how strongly a resistance mutation is favored (Fig. 4, Fig. S9). We focused on nitrofurantoin, the drug against which antagonistic partners blocked resistance most completely (Fig. 2C). We selected four nitrofurantoin-resistant *Elux* strains (M1–M4) spanning different resistance levels and mutations (Fig. 4A). M1 and M2 came from populations evolved in monoculture, and M3 and M4 from pairs with *E. faecalis*. Each was compared with the ancestor*, Elux*_anc_, without antibiotic and at 3 µg/mL and 6 µg/mL nitrofurantoin, concentrations that cut the yield of *Elux*_anc_ by ∼30% and ∼40%, respectively (Fig. S9A). In monoculture, the resistant mutants showed little fitness cost and outgrew the ancestor as soon as the drug was present. Only M4, the least resistant of the four, lost ground under the drug (Fig. S9A). We then repeated the comparison in pairs with 68 UTI isolates (Methods “Relative fitness of mutants”).

**Figure 4.**
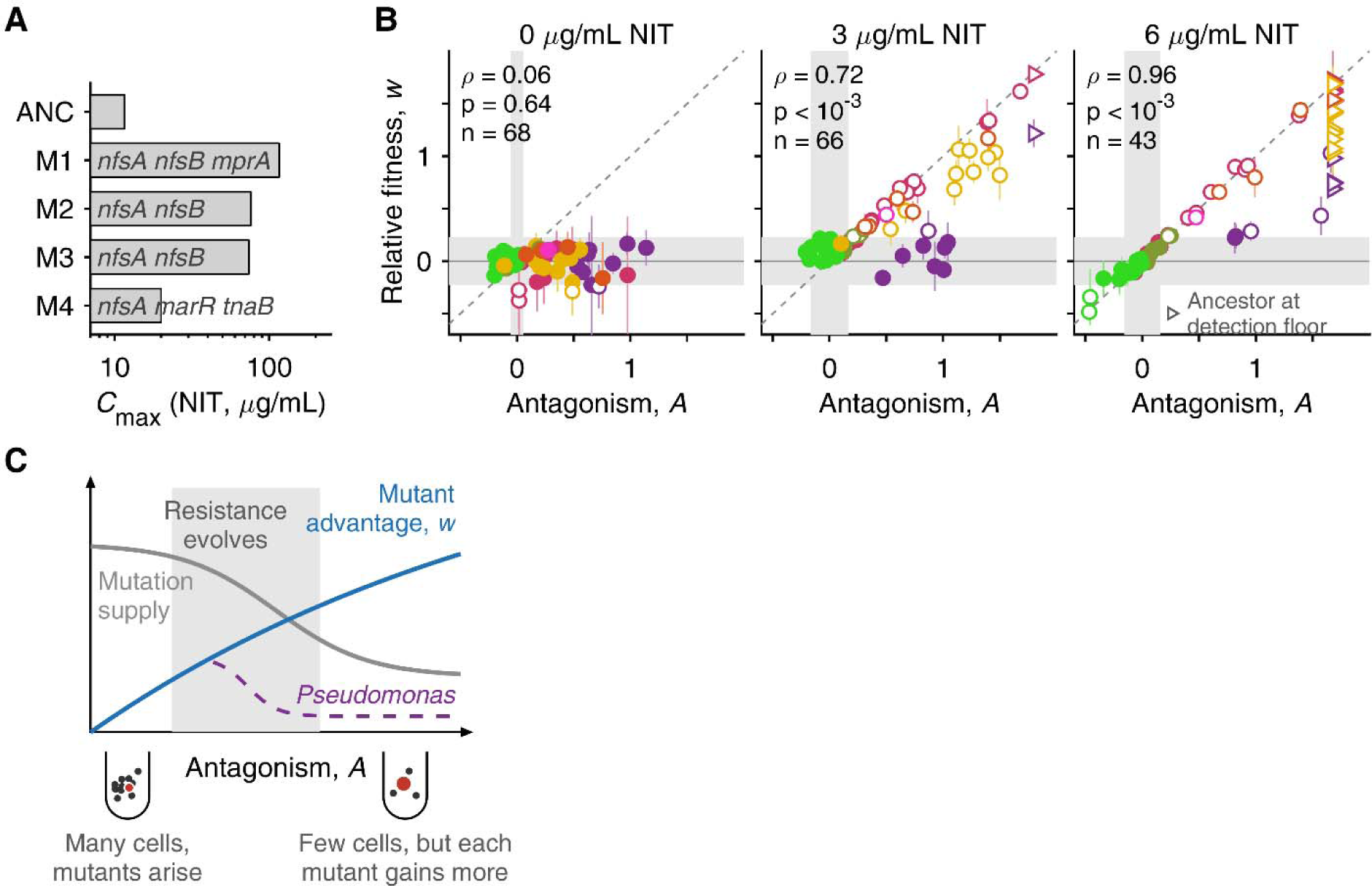
The same antagonism that constrains resistance evolution amplifies the advantage of resistant mutants, except alongside *Pseudomonas*. A) Resistance (*C*_max_, in µg/mL nitrofurantoin) in the ancestor *Elux*_anc_ (ANC) and the four mutants M1–M4 used here, with their key mutations; full genotypes in Data S1. B) Relative fitness of the resistant mutants against partner antagonism, at 0, 3 and 6 µg/mL nitrofurantoin (NIT). Antagonism, *A*, is the partner-induced reduction in ancestral *Elux* yield relative to monoculture (log_10_); the vertical gray band marks neutral interactions (0 ± 2 SD of *A* across *Elux* monoculture wells at each concentration), antagonistic partners to its right, facilitative to its left. Relative fitness, *w*, is the partner’s effect on a mutant’s yield minus its effect on the ancestor’s yield (log_10_), so *w* = 0 when the partner affects mutant and ancestor equally, and *w* = *A* (dashed line) when it suppresses only the ancestor (Methods). Each marker is the mean *w* of the four mutants for one partner strain (68 strains × 4 mutants); whiskers, ±1 SD across mutants; colors as in Fig. 1. The horizontal gray band is 0 ± 2 SD of the partner means at 0 µg/mL (measurement noise without drug); filled markers fall within it, indistinguishable from *w* = 0. Triangles mark partners that drove the ancestor to the detection limit, so *A* and *w* are lower bounds; these are excluded from the Spearman correlations shown in each panel (2 at 3 µg/mL, 25 at 6 µg/mL). C) Schematic of the two opposing effects of antagonism. Antagonism lowers the supply of resistance mutations (gray), but raises the advantage of each mutant that arises (relative fitness, *w*; B). Resistance evolves where both are appreciable (shaded). *Pseudomonas* partners are the exception, leaving the mutant advantage near zero (dashed purple).

Against that monoculture baseline, the partner determined the size of the mutant’s advantage. We compared the mean relative fitness of the resistant strains (*w*) with the strength of antagonism of their partner (*A*; Fig. 4B). In the absence of drug, partners held mutants and ancestor down alike (Fig. 4B). With nitrofurantoin, a simple relation emerged. The more strongly a partner suppressed the ancestor, the larger the mutant’s advantage (ρ = 0.72 at 3 µg/mL and 0.96 at 6 µg/mL; Fig. 4B). The partners’ own nitrofurantoin resistance did not explain this relation (Fig. S9C). In effect, resistance mutations did more than blunt the drug’s efficacy. They also released the mutants from part of the competition their ancestor faced, the effect known as competitive release^47,48^.

Mutants paired with *E. coli* were released almost entirely from the antagonism experienced by the ancestor (*w* ≈ *A*). With *Proteus* the release was only partial (Fig. 4B). *Pseudomonas* deviated from this trend altogether. Its nine isolates, spanning *P. aeruginosa*, *P. fluorescens* and *P. luteola,* were strong antagonists, yet seven of them gave no detectable advantage to any mutant at 3 µg/mL (Fig. 4B, Table S3). The mutants kept the advantage their resistance confers in monoculture (Fig. S9A), but alongside these partners, competitive release did not amplify it. Antagonism, then, acts on resistance twice, in opposite directions: it shrinks the ancestral population and with it the supply of new mutations, while amplifying the advantage of any mutant that does arise (Fig. 4C). The balance between the two decides whether resistance evolves at all. For most partners, a larger *Elux* population should therefore restore resistance evolution. *Pseudomonas* should be the exception, since it shrinks the focal population without raising the mutant’s advantage.

### Alongside Pseudomonas, resistant lineages are limited in their spread, not their emergence

To test that prediction we needed larger and more numerous cultures than feedback control allowed, so we switched to a fixed-drug schedule (Fig. 5, Fig. S10, Methods “Fixed-drug schedule evolution experiment”). With it, we compared several nitrofurantoin ramps, running *Elux* alone and in pairs with four environmental *Pseudomonas* isolates (Table S4). Under one concentration ramp, monocultures reliably evolved resistance, reaching a five-fold higher MIC within two weeks (∼126 generations; Fig. 5A,B, Fig. S10). In co-culture with any of the four partners, *Elux* instead went extinct once the antibiotic concentration approached its ancestral MIC (Fig. 5B, Fig. S10A,B).

**Figure 5.**
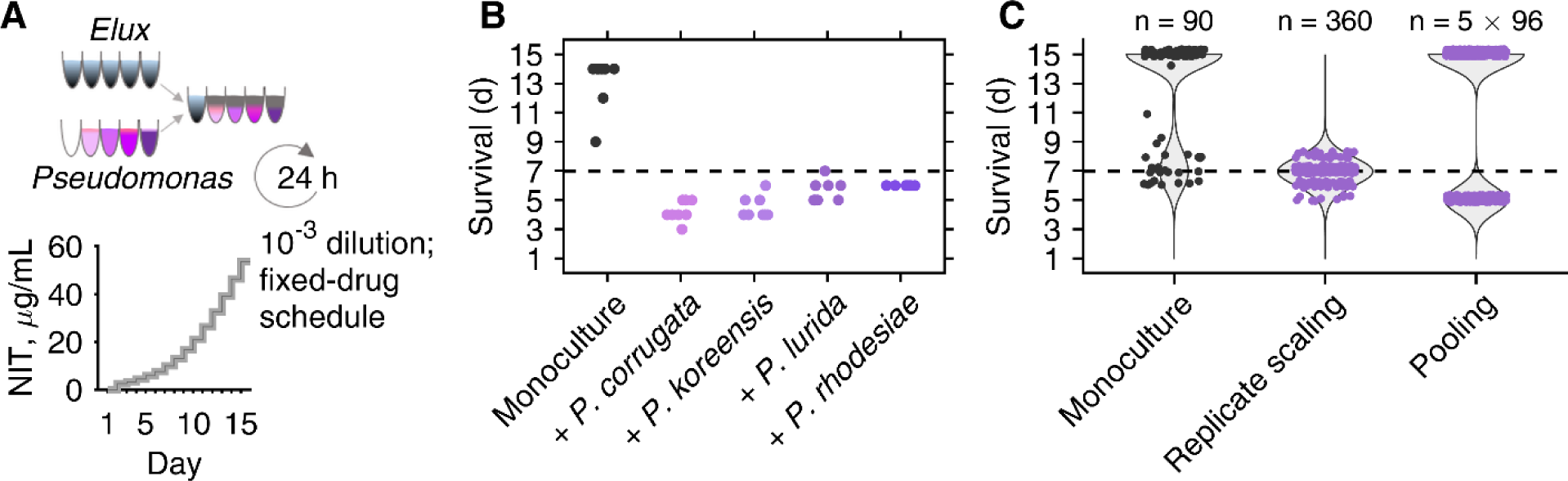
Increasing the number of independent populations does not restore resistance evolution alongside *Pseudomonas lurida*, but connecting them does. A) Design of the fixed-drug schedule experiment. *Elux* was grown alone or paired 1:1 with a *Pseudomonas* isolate and transferred every 24 h at a 10^−3^ dilution under the fixed nitrofurantoin ramp shown at the bottom (Methods, “Fixed-drug schedule evolution experiment”). B) Survival time of *Elux* in monoculture (*n* = 9) and in co-culture with *P. corrugata* (*n* = 9), *P. koreensis* (*n* = 8), *P. lurida* (*n* = 8) and *P. rhodesiae* (*n* = 7). **C)** Survival time of *Elux* in monoculture (*n* = 90) and in co-culture with *P. lurida*, run either as 360 independent replicates (replicate scaling) or as five metapopulations of 96 cultures pooled and redistributed at every transfer (pooling). Violins show the distribution across cultures. Pooling mixes the 96 cultures of a metapopulation at every transfer, so they share a survival time. In B and C, each point is one culture and survival time is the last day on which *Elux* luminescence exceeded the detection threshold (Methods). The dashed line marks the day on which the *Elux*_anc_ MIC was reached (day 7).

We then tried to rescue resistance evolution by enlarging the focal population, using *P. lurida*, the partner with the strongest negative effect on *Elux* yield over time (Fig. S10C,D). Scaling the culture volume up by two orders of magnitude (from 200 µL plates to 2 mL tubes and 20 mL flasks) killed *Elux* in co-culture within five days even without antibiotic, probably through differences in oxygenation. We therefore did not pursue this strategy (Fig. S10E). Two further strategies instead multiplied the number of independent cultures a hundred-fold. In one, the 360 co-culture replicates remained independent throughout. In the other, five replicate metapopulations were created by pooling 96 cultures each and redistributing them before every transfer (Methods). A lineage that arises in one well can therefore spread through the whole metapopulation^14,49,50^, whereas in the independent replicates it cannot.

More replicates did not help. *Elux* failed to evolve resistance in any of the 360 co-cultures and generally went extinct around the time its ancestral MIC was reached (Fig. 5C). It failed even though, over the first five transfers (up to 5.6 µg/mL nitrofurantoin), the total *Elux* population in co-culture was at least four times larger than in the individual monoculture replicates that typically evolved resistance. That excess disappeared as the nitrofurantoin concentration approached the ancestral MIC (Fig. S10F). As a result, multiplying independent populations increased the mutation supply only while the drug concentration remained below the ancestral MIC.

Connecting the populations did help. With pooling and redistribution at each transfer, *Elux* survived until the end of the experiment and evolved resistance in three out of five lines (Fig. 5C). Ninety-six populations connected by mixing succeeded, whereas 360 kept apart all failed. The two arms were matched in the factors that govern a mutant’s escape from genetic drift within a well (volume, bottleneck and selection coefficient). They differed only in how far a lineage that had taken hold could spread. Alongside *Pseudomonas*, the limiting step is therefore the spread of resistant lineages rather than their emergence, and migration between populations partly lifts that limit.

### Co-culture selects the same canonical resistance genes as monoculture but opens alternative routes

Antibiotic selection, not the partner, dominated which genes were mutated. We sequenced the whole genomes of 117 *Elux* isolates from 63 populations spanning all culture and drug treatments at the end of the experiments (Fig. 6, Data S1, Methods). We found no evidence of common adaptation to the growth medium or to co-culture, but strong, repeated enrichment of mutations in canonical resistance genes (Fig. 6A,B). Under nitrofurantoin, these were *nfsA* and *nfsB* (*p* = 2.20×10^−8^ and *p* = 1.84×10^−8^, respectively; Fig. 6A), the nitroreductase genes whose loss is the primary route to nitrofurantoin resistance in *E. coli*^41^. Under ciprofloxacin, *gyrA* and *ompF* were enriched (*p* = 9.55×10^−10^ and *p* = 6.50×10^−7^, respectively; Fig. 6B). *gyrA* encodes the gyrase subunit targeted by ciprofloxacin^51,52^, and *ompF* encodes an outer membrane porin whose loss lowers drug uptake^53^. We also detected no difference in the number of fixed mutations per sequenced clone between co-culture and monoculture under either drug (χ² = 1.25, *p* = 0.26 for nitrofurantoin; χ² = 2.34, *p* = 0.13 for ciprofloxacin; Poisson rate test). The same held in the fixed-drug schedule experiment (χ² = 0.14, *p* = 0.71). Equal mutation counts in sampled clones do not necessarily mean equal mutation supply, since an observed mutation depends on both how many mutants arise and whether they spread.

**Figure 6.**
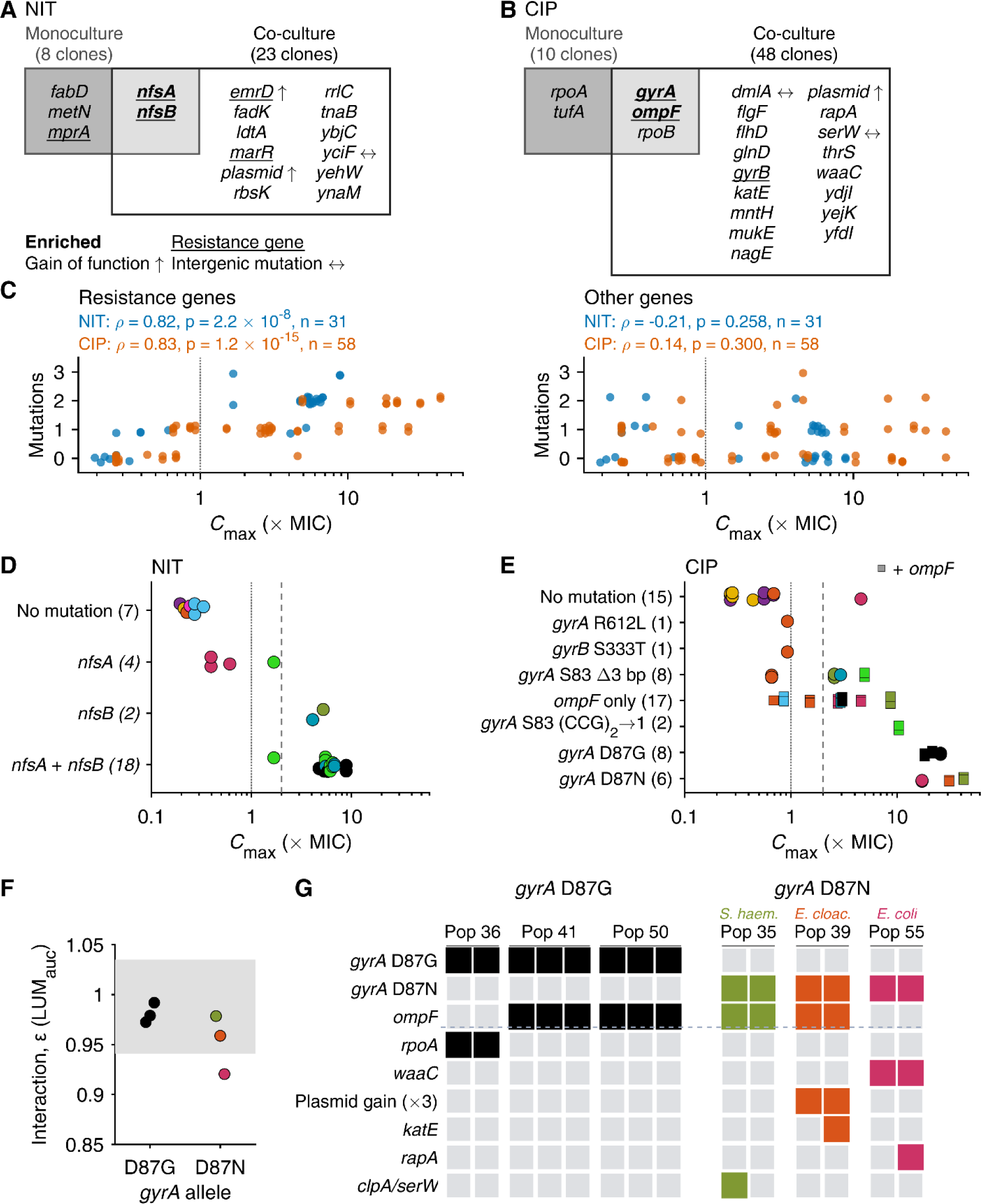
Canonical resistance genes dominate in both monoculture and co-culture, but co-culture fixes different *gyrA* alleles. **A, B)** Genes mutated in clones from monoculture- and co-culture-derived populations under nitrofurantoin (NIT, A; 8 and 23 clones) and ciprofloxacin (CIP, B; 10 and 48 clones). Boxes show genes mutated only in monoculture (left), only in co-culture (right), or in both (overlap). Bold, significantly enriched (*p* < 0.05; Methods); underlined, known resistance targets; ↑, amplification or horizontal gene transfer (gain of function); ↔, intergenic mutation (Data S1). **C)** Fixed mutations per clone in resistance genes (left) and in all other genes (right) against *C*_max_, in multiples of the ancestral MIC, for NIT (blue) and CIP (orange); points are jittered vertically and the dotted line marks 1× MIC. **D, E)** Resistance genotypes of the sequenced clones against *C*_max_ under NIT (D) and CIP (E), ordered by median *C*_max_ with unmutated clones at the top; numbers give the clones per genotype. Monoculture clones are black, co-culture clones colored by partner as in previous figures; squares in E mark clones that also carry an *ompF* mutation. Dotted and dashed lines mark 1× and 2× MIC. **F)** Interaction ε (LUM_auc_) of the populations in which *gyrA* D87G or D87N arose; each point is one population, colored as in D and E. The gray band marks neutral interactions (mean ± 2 SD of the *Elux* monoculture controls). **G)** Genotypes of the clones carrying *gyrA* D87G (left; three monoculture populations) or D87N (right; co-cultures with *S. haemolyticus*, *E. cloacae* and *E. coli*). Columns are clones, grouped by population, and rows are mutated loci; filled cells mark a mutation, black for monoculture and in the partner color for co-culture. Loci above the dashed line are resistance genes. Populations numbered as in Data S1.

How far resistance evolved showed in the genotype, both in how many resistance mutations fixed and in which ones. The number of mutations in resistance genes correlated with the dose reached; the number outside resistance genes did not (Fig. 6C). The specific resistance mutations that fixed tracked the resistance level reached (Fig. 6D,E). Under nitrofurantoin, the two populations sequenced from sub-MIC doses carried single *nfsA* mutations, whereas those reaching higher doses carried loss-of-function mutations in both *nfsA* and *nfsB* (Fig. 6D). Under ciprofloxacin, *ompF* inactivation and partial loss-of-function mutations in *gyrA* occurred across the full range of doses, with *gyrA* D87 alleles at the highest doses (Fig. 6E). Partners therefore acted on the mutations mainly through the drug dose: the dose set the strength of selection, and selection set the number and type of resistance mutations that fixed.

Rarer events, though, were partner-specific. *Elux* acquired plasmids by horizontal gene transfer in two co-culture populations, with *E. coli* and *E. cloacae* partners (Data S1). None of the five plasmids carried a resistance gene, but one encoded the microcin B17 operon implicated in interference competition^54^. IS1-mediated deletions spanning *flhD*, a regulator of motility and stress response^55,56^, occurred only with *P. aeruginosa* partners. Two further co-culture populations reached high nitrofurantoin doses without a canonical *nfsA* mutation. They instead carried loss-of-function mutations in *nfsB* and *ybjC*, which is co-transcribed with *nfsA* and whose loss may indirectly impair NfsA function. All three routes appeared only in co-culture, though each is too rare to test statistically.

The clearest case of context-specific mutation concerns a single codon. Of the four enriched genes, *gyrA* alone is essential^57^. A resistant gyrase must therefore remain functional, which is why resistance arose through partial loss-of-function alleles rather than inactivation. We identified five distinct *gyrA* variants across 25 sequenced clones, and two of them sorted perfectly by context. D87G appeared in eight clones from three independent monocultures and nowhere else. D87N appeared exclusively in six clones from co-cultures with *S. haemolyticus*, *E. cloacae* and *E. coli* (Fig. 6E–G). Neither the partner’s effect on population size nor the dose reached separated them. The ε values of these three co-cultures ranged from neutral to mildly antagonistic and overlapped with those of the D87G monocultures (Fig. 6F). The two sets of clones also did not differ in their accompanying mutations (Fig. 6G). Ecological context therefore determined not only how far resistance evolved, but which allele prevailed. The allele it favored, D87N, is also the more common of the two among clinical isolates^51,52^.

## Discussion

We set out to ask how neighboring bacteria affect resistance evolution, and found that they act at several stages, in opposing directions. Feedback control on the focal strain’s own abundance kept it coexisting with its partners under selection (Fig. 1), and across 69 partners the strength of antagonism set how far resistance evolved (Fig. 2). That constraint did not come from mutation supply alone. Antagonistic partners also amplified the advantage of any resistant mutant that appeared, so the two effects pulled against each other. *Pseudomonas* isolates erased that advantage altogether (Fig. 4). Alongside *P. lurida*, a hundred-fold more populations could not rescue resistance, whereas connecting them could. The partner blocks the spread of a resistant lineage rather than its appearance (Fig. 5). Finally, co-culture selected the same canonical resistance genes as monoculture but reached them by partly different routes, including a *gyrA* allele that never arose alone (Fig. 6).

Antagonistic partner strains generally slow or block resistance evolution^25,26,58^. Our results show that the strength of this effect depends on the antibiotic and on partner traits (Fig. 2). However, antagonism does more than shrink the focal population. Nitrofurantoin-resistant mutants still held a clear advantage over their sensitive ancestor in most co-cultures, especially with intraspecific partners, where competitive release should be strongest (Fig. 4B). The advantage was intermediate with *Proteus* partners, as expected if the ancestor is already partly protected and the mutant gains less from resistance. The fitness effect of a resistance mutation therefore depends on the ecological background in which it arises. This is a form of epistasis between genotype and community, reminiscent of the global epistasis proposed for community function^59^. The flip side is that the advantage vanished with neutral or facilitative partners (Fig. 4B). Resistance, once gained, also broke the coexistence that had supported it (Fig. S5). A sensitive strain can be carried by its neighbors, but the mutation making it resistant also renders their support obsolete.

In some antagonistic interactions, the partner held back resistant lineages more than its effect on population size can explain. This was clearest for *Pseudomonas*, where mutants were suppressed as strongly as the ancestor. Competitive release did not operate, even though the advantage conferred by resistance itself remained (Fig. 4B, Fig. S9A). Interference competition may inhibit mutants and ancestor equally, which would explain their weak advantage at sub-MIC concentrations. Secondary metabolites produced by *Pseudomonas* may even penalize the mutants specifically. The nitroreductases NfsA and NfsB are implicated in oxidative-stress defense^60^ and could modify redox-active compounds such as pyocyanin^61^. Mutants that have lost nitroreductase function would then pay an extra cost with such partners at low antibiotic concentrations. We tested only a few isolates, so how general this effect is across other *Pseudomonas* species and focal strains remains to be seen.

The metapopulation experiment confirms that this constraint is not simply one of population size (Fig. 5C). A similar effect of metapopulation structure enabling resistance evolution in an intraspecific interaction was recently reported^14^. Two demographic alternatives remain. The first is demographic rescue, whereby pooling replenishes wells from neighboring populations, allowing those that would have gone extinct to persist. Consistent with this, the two pooled lines that failed died at the same concentration as the separated ones, because rescue extends how long a population survives rather than changing the dose it can tolerate. The second alternative is mutation supply: pooling also allows a single lineage to grow 96-fold larger, which matters if resistance at these doses requires more than one mutation, as is the case with nitrofurantoin resistance (Fig. 6C,D). Our design does not distinguish between these demographic routes and a partner-specific effect on mutant spread. Telling them apart is an interesting next step.

Co-culture evolution experiments are a useful stepping stone between *in vitro* monocultures and *in vivo* infections. Antibiotics often destabilize microbiomes *in vivo*^62^. Our initial protocol, which set the dose based on total population size, did the same, collapsing stable co-cultures into monocultures (Fig. 1C). In polymicrobial infections, however, pathogenic strains often coexist stably even under treatment^63^. Feedback control on the *Elux* population maintained stable co-cultures, mimicking settings in which strains of differing resistance coexist under sub-MIC antibiotics^22,64–66^. Antibiotics also stabilized some antagonistic pairs rather than disrupting them (Fig. 1C), consistent with evidence that toxic environments can mask such interactions^67^. This rescue often involved *Proteus*, which can raise medium pH through ammonia production and thereby lower antibiotic efficacy^38^. That protection never translated into faster resistance evolution. Conversely, co-cultures with facilitative partners were disrupted once the focal strain gained nitrofurantoin resistance (Fig. S5), resembling cases in which a protector collapses once the strain it shelters evolves resistance^68^.

The same canonical resistance genes dominated regardless of context, echoing evidence that genetic adaptation remains largely parallel even with interacting species^69^. Yet co-culture produced *gyrA* D87N, an allele our monocultures never yielded and the variant more often found in patients (Fig. 6E–G). Even a two-strain co-culture may therefore reflect clinical selection better than a monoculture.

Predicting antibiotic resistance, a central goal of precision medicine, requires integrating ecological and evolutionary processes^70,71^. The ecological interaction and the partner’s phylogenetic group predicted the extent of resistance evolution well under nitrofurantoin but much less under ciprofloxacin (Fig. 3C). For ciprofloxacin, the limit on prediction appears to lie in evolution itself rather than in the model, since replicate experiments with the same partner captured only about 50% of the variance (Fig. 3C). This contrast between the two drugs echoes earlier monoculture work, which likewise found nitrofurantoin resistance to evolve more repeatably in the wild-type background than resistance to other antibiotics^29^. Adding the partners’ own resistance improved the ciprofloxacin predictions, and this trait correlated with the extent of evolution under both drugs (Fig. 3A,B). Knowing how resistant a community’s other strains are therefore helps to predict how resistance will evolve in a focal strain.

Our design is a tractable model system for a polymicrobial infection, not a replica of one. It omits the host and its immune system, which impose their own selection on the community during infection. The focal strain is a laboratory *E. coli* rather than a clinical isolate, yet it mutated the canonical clinical targets, *nfsA*, *nfsB*, *gyrA* and *ompF.* One allele, *gyrA* D87N, arose only in co-culture and is the more common of the two in the clinic. *De novo* mutation is also only one of the routes by which resistance appears in patients, alongside standing variation and horizontal gene transfer. All novel alleles begin as mutations, so the community context in which they arise underlies those routes as well.

Together, our results separate two effects that a multispecies context normally conflates: the supply of resistant mutants and the advantage that lets them spread. Antagonism pushes these in opposite directions, and some partners suppress both at once. Future work can incorporate standing genetic variation and horizontal gene transfer, and ask whether the suppression of mutant spread and the prediction from partner traits hold across further focal species, antibiotics and more complex communities. Whether resistance evolves at all, and which allele prevails, depends in the end on the neighborhood as much as on the drug.

## Methods

### Growth medium, drugs, strains, and materials

Artificial Urine Medium (AUM) was prepared as described previously^38^. Isolates were identified on CHROMagar Orientation (Chromagar; Mast Diagnostica). Stock solutions were prepared for nitrofurantoin (NIT; Sigma-Aldrich N7878) at 10 mg/mL in dimethyl sulfoxide and for ciprofloxacin (CIP; Sigma-Aldrich 17850) at 1 mg/mL in H_2_O with 1 mM HCl).

The focal strain, *Elux*, is an *E. coli* MG1655 strain with a chromosomally integrated *luxCDABE* operon^72^ introduced via plasmid pBJ6 (Addgene plasmid # 167135). Urinary tract infection (UTI) isolates (Fig. S1A, Table S1) came from a characterized collection^31,38^. Quartets were designed from combinations previously predicted to be stable^38^, with the resident *E. coli* strain in each community replaced by *Elux* (Fig. S1B). Three contaminated UTI isolates were excluded from evolution datasets: *Enterococcus faecalis* (isolate 8), *Pseudomonas aeruginosa* (isolate 18), and *Staphylococcus capitis* (isolate 34), resulting in 69 partner strains (Table S1).

### Co-culture experiments

Glycerol stocks were arrayed into master 96-well plates in an arbitrary layout, leaving wells for blank (bacteria-free) controls and *Elux* monocultures. For quartets, the three constituent UTI strains were combined 1:1:1. *Elux* was grown separately in 20 mL AUM (100 mL Erlenmeyer flask, 30°C, 225 rpm; *Innova* 44, New Brunswick) for 48 h to saturation, then arrayed with glycerol (15% v/v) complementary to the UTI-strain plates, so that each combined pair of plates contained at least 12 blank wells, 12 *Elux* monocultures, and co-cultures of *Elux* with each partner in the remaining wells. Cultures were revived by pin-transfer (VP408, V&P Scientific) of glycerol stocks into 200 µL fresh AUM at a 10⁻³ dilution and grown to saturation (30°C, shaking, 48 h). Co-cultures were then initiated by mixing saturated cultures 1:1 and pin-transferring at a 10a³ dilution into fresh AUM (Fig. 1A,B).

### Yield

Population growth was tracked by bioluminescence (relative light units, RLU) or optical density (OD_600_). RLU was corrected for well-to-well crosstalk as described previously^73^ to obtain processed luminescence (LUM). OD_600_ was background-corrected by subtracting the mean OD_600_ of empty wells at the start of the experiment. Yield was defined as the median of the four highest values per growth cycle (LUM_max_ or OD_max_). Yield as area under the curve (LUM_auc_) was calculated by trapezoidal integration of log(LUM) or log(OD) over time.

Relative yield was converted to cell number using a calibration of colony counts against LUM_max_ measured for *Elux* in monoculture and in co-culture with five partner species, with and without nitrofurantoin^25^. Re-expressing that calibration in terms of relative yield gives log₁₀(CFU/well) = 1.36 · log₁₀(*N*_0_) + 7.8 (*R*² = 0.85, *n* = 32 samples), where *N*_0_ is yield relative to the median LUM_max_ of *Elux* in drug-free monoculture. Cell numbers per milliliter are five times the per-well values, for the 200 µL culture volume.

### Feedback-controlled evolution experiments

Evolution experiments were initiated as in the co-culture protocol above and transferred to an automated platform (Supplementary Methods)^29^. Population size was monitored every ∼40 minutes after vigorous shaking (10 s, 1000 rpm). Serial transfers were performed with or without antibiotic using this platform with custom Python scripts (adapted from^29^) (Fig. 1B). Transfers were done every 24 hours in AUM to allow saturation where interactions are strongest^74,75^. Plates were saved at −80°C daily after adding glycerol to a final concentration of 15% (v/v).

### OD-feedback control (based on total population size)

At each transfer, 6 µL of culture was diluted into 200 µL fresh medium with or without NIT. The first drug transfer used 0.65 µg/mL NIT for all cultures; thereafter concentration was adjusted based on OD_max_: either increased 1.5-fold for OD_max_ ≥ 0.12, held constant for 0.048 < OD_max_ < 0.12, or decreased 1.5-fold for OD_max_ ≤ 0.048, up to a ceiling of 126 µg/mL (reached after 15 transfers). *Elux* survival was tested by outgrowth on AUM and luminescence measurements on day 3 and every second day from day 7 to 15 (Fig. 1C, Fig. S2).

### LUM-feedback control (based on *Elux* population size)

#### Nitrofurantoin

Yield (*N*) was calculated as LUM_max_ for each growth cycle. The median LUM_max_ of *Elux* in drug-free monoculture on day 1 (*N*_start_; ≈ 10^8^ CFU/well) served as the reference yield. Transfer volumes were adjusted per culture to deliver ≈10% of *N*_start_ (≈ 2×10^5^ CFU/well) and bounded between 6 and 20 µL. Cultures whose yield had fallen below that reference, as was usual under drug and in co-culture, reached the 20 µL bound, so their realized inoculum was correspondingly smaller. The first transfer was with 2.6 µg/mL NIT. From the second transfer onward, drug concentration was adjusted per culture to target 20% of *N*_start_ (*N*_target_ = 0.20; ≈ 7×10^6^ CFU/well). For each culture *i*, relative yield after a growth cycle was *N*_rel_ = *N_i_*/*N*_start_, bounded between 0.001 and 1.5 to avoid extrapolation beyond the measurable range. The required drug concentration to achieve N_target_ was determined using the slope of the linear phase of the dose-response curve (*m_DRC_*) of the ancestral *Elux* strain grown in monoculture (Fig. S3A,B). The drug adjustment factor, *f_i_*, was computed as: *f_i_ = (N_rel_ − N_target_) × (1⁄m_DRC_*), capped at a maximum f*_i_* = 3 to prevent excessive dosages. The target drug concentration, C*_target_*, was then calculated as: C*_target_* = exp(*f_i_*) × C*_current_*, where C*_current_* is the antibiotic concentration applied in the previous transfer to culture *i*. C*_target_* for NIT was constrained to a minimum of 0.012 µg/mL and a maximum of 260 µg/mL (Fig. 1D, Fig. S3A).

#### Ciprofloxacin

The protocol was adapted to CIP, using LUM_auc_ to estimate yield. To reduce extinction and enable adaptation in CIP, the protocol consisted of two initial transfers with low, constant CIP concentrations (0.0023 and 0.0028aµg/mL). Starting with the third transfer, CIP concentration was updated based on LUM_auc_-derived yield, which provided a more sensitive dose-response curve compared to LUM_max_. The culture inoculum was 10% of N_start_, limited by a 6–20 µL transfer range. The target yield was 45% of N_start_ (N_target_ = 0.45; ≈ 10^3^ CFU/well). CIP concentration was bounded between 8×10^−4^ and 0.52 µg/mL (Fig. S3B). This protocol sustained evolution in most *Elux* monocultures through transfer 8, after which extinctions became frequent and stochastic across all conditions, likely reflecting the low targeted population size (Table S2). Unless stated otherwise, all following analyses were performed in MATLAB R2019a (MathWorks).

#### Number of generations

The number of generations (*G*) was calculated as described in^76^, using the adapted formula: *G* = log_2_(*N_ti_*⁄(*N_ti−1_* × *V_i_*⁄200 μL)), where *N_ti_* and *N_ti−1_* are the yields (calculated as in each experiment) after the current and previous 24-h growth cycles, respectively, *V_i_* is the culture volume transferred in cycle *i*, and 200 µL is the total culture volume (Fig. 3A). The reported value in the Results section is the median across all wells.

#### Ecological interactions

Ecological interactions (ε) were measured using a semiquantitative approach^77^ based on luminescence. Interactions reflect the effect of partner strains on the focal strain’s growth in the absence of antibiotic: ε = *N_c_*⁄*N_m̅_*, where N*_c_* is the yield of *Elux* in a given co-culture, and *N_m̅_* is the median yield of *Elux* in monoculture replicates. Yields were calculated as the mean LUM_max_ or LUM_auc_ of *Elux* across the first three days from drug-free cultures. Interactions were classified as antagonistic, neutral, or facilitative; thresholds were set as the mean ± 2 sample standard deviations of the monoculture controls (Fig. S6).

#### Growth rate

Maximum growth rate (*g*_max_) was estimated by sliding-window linear regression: for each growth curve, the slope of log_2_(LUM) or log_2_(OD) against time was calculated over consecutive four-point windows, and the steepest slope among windows with *R*² > 0.97 was taken as *g*_max_. Curves for which *g*_max_ could not be estimated reliably (no window met the threshold, or the best slope was negative) were treated as missing data in analyses involving *g*_max_. The same approach, substituting *g*_max_ for LUM_max_ (see below), was used to quantify interactions based on growth rate (Fig. 3A).

#### Resistance

The highest dose a population sustained, *C*_max_, was calculated as the mean of the three highest antibiotic concentrations applied during the experiment. Resistance as fold-increase was calculated as *C*_max_ divided by the ancestral MIC (*Elux*_anc_, 11.57 µg/mL for NIT and 0.0092 µg/mL for CIP; Fig. S3).

Resistance as an MIC proxy was obtained from dose-response curves: saturated overnight cultures were diluted 10a³ into 96-well plates spanning an antibiotic concentration gradient (see below). Plates were transferred to the robotic platform for incubation and RLU or OD600 measurements every 30–40 min for 24–48 h. Yield at each concentration was normalized to the drug-free yield for that culture; growth was scored positive above a normalized yield of 0.15. The MIC proxy reported is the lowest concentration with normalized yield below that threshold.

Antibiotic concentration gradients were matched to the resolution each assay required (all values in µg/mL). MICs of the UTI partner isolates were measured over standard two-fold dilution series from 1.3 to 166.4 µg/mL NIT and from 0.002 to 8.192 µg/mL CIP (Fig. 3B, Fig. S1, Fig. S9). Dose-response curves of the ancestral *Elux* strain used 21 concentrations spanning 0.26–22 µg/mL NIT, and 0.000289–0.0164 µg/mL CIP (Fig. S3). Resistance of the evolved populations was measured over a range extended above the ancestral MIC: 1.3–20.8 µg/mL NIT in two-fold steps continued to 193.72 µg/mL in 1.25-fold steps (15 concentrations), and 0.002–0.512 µg/mL CIP in two-fold steps (9 concentrations) (Fig. 2). Every series included a drug-free control.

#### Expected dose

Because the LUM-feedback control protocols set the concentration from the yield of *Elux* alone, the dose a population receives depends on its ecological interaction in the absence of evolution. To account for this, we defined a model-based expected concentration, *C*\*, per well from the interaction measured in the drug-free replicates of the same culture (ε), the slope of the ancestral dose-response curve (*m*_drc_), and the starting dose (*C*_start_), as *C*\* = *C*_start_ × exp((ε − *N*_target_)/*m*_drc_) (Fig. 2D,E, Fig. S3C). This expression serves as a reference for the contribution of the feedback protocol and assumes that the partner’s drug-free effect on yield is a constant offset in relative yield across antibiotic concentrations.

#### Extent of evolution and factors

The extent of resistance evolution of a strain, Δ*C*, was defined as the mean over its replicate populations of log_10_(*C*_max_ / *C*\*), where *C*_max_ and *C*\* were calculated as the geometric mean of the replicates in each population, and expressed as multiples of the ancestral MIC. Δ*C* is zero for a population that reached only the dose its drug-free interaction predicts, and positive for one that sustained more (Fig. 3). Strains whose ε lay at or below the target yield, *N*_target_, in each protocol (ε (LUM_max_) ≤ 0.20 for NIT, ε (LUM_auc_) ≤ 0.45 for CIP) were excluded, because for them no dose satisfies the set point; this left 60 and 66 partner strains out of 69 under NIT and CIP, respectively. The candidate factors were the effect of the partner on *Elux* growth rate (*E*_g_), the partner’s own resistance (*R*_u_, log₂ MIC proxy), its yield in monoculture (*K*_u_, log₂ OD) and the number of generations the evolving population completed (*G*, see above); *G* is an outcome of the experiment rather than a partner trait and is reported alongside the three partner traits for comparison. The ecological interaction ε (LUM_max_) was treated throughout as a confounder, and in one variant of each analysis the partner’s group based on phylogeny (*T*) was included as a second confounder. Seven groups were considered: *Enterococcus* (*E. faecalis*, *E. faecium*), *Staphylococcus* (*S. aureus*, S*. haemolyticus*, *S. simulans*), *Pseudomonas* (*P. aeruginosa*, *P. fluorescens*, *P. luteola*), *Proteus*/*Morganella (P. mirabilis*, *M. morganii*), *Escherichia coli*, KECs (*Klebsiella pneumoniae*, *K. oxytoca*, *Enterobacter cloacae*, *Citrobacter koseri*) and *Serratia*/*Pantoea* (*S. liquefaciens*, *P. agglomerans*) (Fig. S1).

#### Correlation analyses

Each candidate factor was related to Δ*C* in two ways. The unconditioned Spearman rank correlation across strains describes the factor’s overall association with the extent of evolution, Δ*C*. The partial Spearman rank correlation given the confounders isolates the part of that association that is independent of the ecological interaction. The confounder contribution was summarized as the fitted values of an ordinary least-squares regression of Δ*C* on the confounders (ε, with or without T), estimated on the set of strains per antibiotic (60 and 66 for NIT and CIP, respectively); for each candidate factor the partial Spearman correlation between Δ*C* and that factor, conditioning on these fitted values, was computed on complete cases with the pcor function of the R package ppcor^78^, which also provided the reported p-values. *p*-values were corrected by the Benjamini–Hochberg procedure within each antibiotic (Fig. 3A,B).

#### Cross-validated prediction of Δ*C*

To obtain a reference for the variance that can be explained in principle, each individual replicate measurement was predicted by the mean Δ*C* of the remaining replicates of the same strain, excluding the measurement itself. The reproducibility estimate was the squared Spearman rank correlation between the observed replicate values and these out-of-sample predictions, pooled over all replicates of all strains (60 and 66 strains for NIT and CIP, respectively). This value is the ceiling against which the cross-validated model performance below is judged.

Explained variance was estimated for ordinary least-squares models of strain-level Δ*C* by leave-one-strain-out cross-validation: for each strain, the model was refitted on all remaining strains and used to predict the held-out strain. Levels of categorical predictors that did not occur in a given training set were set to missing, so that the corresponding strain was not predicted and was excluded from the evaluation. Model performance was quantified as the squared Spearman rank correlation between the held-out predictions and the observed values, on the same scale as the replicate reproducibility estimate above. Six models were evaluated per analysis: a base model containing the confounders only (ε, with or without *T*), four models adding one candidate factor each to the base model, and a full model adding all four candidate factors. Models were fitted on the strains with complete data for the predictors they contain (Fig. 3C). All analyses were carried out in R (version 4.6.2).

#### Relative fitness of mutants

Four *Elux* mutants (M1–M4) were selected to span a range of resistance levels (*C*_max_) and origins; M1 and M2 were isolated from monoculture, M3 and M4 from co-culture with *Enterococcus* isolates (Fig. 4A, Data S1). Mutant and ancestral *Elux* strains were grown to saturation in 20 mL AUM and stored separately, in plate layouts complementary to the UTI-isolate plates so that combining them yielded both *Elux* monocultures and pairs. After reviving overnight in drug-free AUM (∼16 h), each of the five *Elux* strains (four mutants plus *Elux*_anc_) was transferred by pinning (10⁻³ dilution) with the UTI-isolate array into fresh AUM containing 0, 3, or 6 µg/mL NIT. The design comprised 11 monoculture replicates and single-replicate pairs for each considered *Elux* strain and NIT concentration. Cultures were then transferred by pinning (10⁻³ dilution) every 24 h at constant NIT concentration for three growth cycles, with RLU measured approximately hourly. The growth of the mutant strains in monoculture was compared with that of *Elux*_anc_ using data from the first transfer, and the data are shown relative to the growth of the ancestral strain without drug (Fig. S9A). For antagonism index and relative fitness of the mutants, data from the third transfer were used to get the effect of co-culture (Fig. 4B, Fig. S9B). From the panel of 72 partner strains, four UTI isolates were excluded from the analysis: *Enterococcus faecalis* (isolate 8) for apparent contamination, and *Serratia liquefaciens (isolate 63) and Citrobacter koseri* (isolates 7 and 75) for inhibiting the growth of *Elux* (Table S1).

For strain s ∈ {anc, mut} at NIT concentration i, the partner effect on yield (*N*) is *P*_s_ = log_10_*N*_s,co,i_ − log_10_*N*_s,mo,i_, where the subscript “co” indicates yield in a given co-culture and “mo” the median value of the 11 *Elux* monoculture measurements for each strain and NIT concentration. The antagonism index is *A* = −*P*_anc_, where “anc” indicates *Elux*_anc_. The difference between genotypes in monoculture is Δ*y* = log_10_(*N*_mut,mo,i_ / *N*_anc,mo,i_) (Fig. S9B), where “mut” indicates a given *Elux* mutant (M1–M4). The relative yield of a mutant is then Δ*N* = log_10_ *N*_mut,co,i_ − log_10_ *N*_anc,co,i_, and the relative fitness attributable to the partner is *w* = Δ*N* – Δ*y* = *P*_mut_ − *P*_anc_ (Fig. 4B, Fig. S9C). A value of *w* = 0 therefore indicates a partner that suppresses mutant and ancestor equally and, since *P*_mut_ = *w* − *A*, the vertical distance from the diagonal *w* = *A* is the effect of the partner on the mutant.

#### Fixed-drug schedule evolution experiment

Experiments were done with M9 minimal medium (0.4% glucose, 0.1% amicase). Four partner strains were selected from a panel of 15 Risk Group 1 *Pseudomonas* isolates (Table S4) based on their ability to support *Elux* survival for five days in the presence of the antibiotics (Supplementary Methods). The isolates were obtained from curated collections of soil isolates^79^, the *C. elegans* microbiome^80^, and the UTI isolate collection used in this study.

A pilot experiment compared antibiotic increase-schedules (Fig. S10), differing in the transfer at which the *Elux*_anc_ MIC was reached (10 µg/mL NIT, 10 ng/mL CIP in M9). Experiments with *Elux* in monoculture or co-culture with each of the four selected partner strains were performed in 7–9 replicates. Cultures were transferred every 24ah via ∼10⁻³ dilutions into fresh M9 medium, either drug-free or supplemented with NIT or CIP. RLU was measured daily before each transfer. A total of 14 transfers were conducted (Fig. 5). Partner-strain-specific evolution patterns were observed with ciprofloxacin (Fig. S10), resembling previous observations from our feedback-controlled experiments (Fig. 2C,D).

Three strategies were compared in co-culture with *P. lurida:* (1) increased volume, where the culture volume was increased to 2amL (in 20 mL test tubes, *n* = 3) or 20amL (in 100 mL flasks, *n* = 3); (2) replicate-scaling, in which 360 co-culture and 90 monoculture replicates were grown in 96-well plates (six wells per plate used as blank controls); (3) pooling (metapopulation), for which five replicates were run, each comprising 96 independent cultures (200 µL) pooled at each transfer into a single recipient, mixed thoroughly, and redistributed in 200 µL per well in new 96-well plates. All experiments were initiated by inoculating saturated overnight cultures of *Elux* and *P. lurida* at a 1:1 ratio for co-cultures in a 10⁻³ final dilution. Cultures were incubated at 30°C with continuous shaking at 800arpm. Transfers were performed every 24ah via 10⁻³ dilutions in M9 medium, with or without NIT (using the NIT7 schedule; Fig. S10). RLU was measured daily by sampling 200aµL from tubes, flasks, or pooled cultures, or by directly reading it on 96-well plates. Samples were taken and frozen on days 6, 9 and 15 (Fig. 5C, Fig. S10F).

#### Whole-genome sequencing

Whole-genome sequencing was performed on *Elux* clones isolated from selected populations, chosen to span the range of partner strains, ecological interactions, and resistance levels observed. Frozen cultures were plated on CHROMagar to isolate single colonies from the day 15 (NIT) or day 8 (CIP) experiments. Ciprofloxacin clones were sampled at day 8, before the end of the 13-day experiment, because many populations went extinct in the final transfers; this earlier time point kept more populations in the sequenced set and avoided conditioning the sample on survival to day 13. For the feedback control experiments, 102 colonies (56 populations) and five *Elux*_anc_ clones were sequenced (Illumina NovaSeq 6000, S4 PE150 XP chemistry; Eurofins Genomics; INVIEW resequencing protocol), yielding ∼5 million paired-end reads at >100× average coverage. For the fixed-drug schedule experiment, 15 colonies (7 populations, final day) and two *Elux*_anc_ clones were sequenced from DNA extracted with the DNeasy Blood and Tissue Kit (Qiagen) at the Cologne Center for Genomics (Illumina 2×150 bp paired-end, >100× average coverage) (Fig. 6, Data S1).

#### Analysis of sequencing data and mutation annotation

Raw reads were trimmed with Trimmomatic v0.40 to remove adapter sequences and low-quality bases. Trimmed reads were analyzed using Breseq v0.39.0^81^. In a first sequencing round, reads were aligned to the *Escherichia coli* str. K-12 substr. MG1655 reference genome (Accession: NC_000913) and to the plasmid pBJ6 sequence using Bowtie2 v2.5.4. The resulting alignments were used to manually assemble the *Elux* reference sequence (ELUX_241121) with SnapGene software (www.snapgene.com). Breseq output files were further inspected and curated using gdtools (Breseq) and custom scripts. Mutations present in the ancestral strain were excluded from the subsequent analysis (Data S1). Further analysis details can be found in the Supplementary Methods.

## Acknowledgments

We thank the whole Bollenbach group for fruitful discussions; Gerrit Ansmann and Theresa Fink for critical reading of the manuscript and continuous advice during the realization of this project; Booshini Fernando and Lucas Goretzky for technical support. We thank Jonathan Friedman and Hinrich Schulenburg for providing the *Pseudomonas* isolates (Table S4). This work was supported by the Deutsche Forschungsgemeinschaft (DFG, German Research Foundation – SFB1310/3 – 325931972 and standalone grant BO 3502/4-1 – 422345533) and a Georg Forster Fellowship of the Alexander von Humboldt Foundation (to AEC). We used the AI assistant Claude (Anthropic) for language editing and to improve code for plotting, as well as the clarity and presentation of the manuscript; the authors reviewed all resulting text and take full responsibility for the content of this paper.

## Author contributions

Conceptualization: AEC and TB. Investigation: AEC and AK. Robotic platform protocol design and troubleshooting: AEC and GP. Formal Analysis: AEC, AK, GP, TW, and JG. Writing – original draft: AEC and TB. Review and editing: AEC, AK, GP, TW, JG, and TB. Supervision: TB. Funding acquisition: TB.

## Supplementary Methods

### Feedback-controlled evolution experiments (extended)

The automated platform comprises an incubator (StoreX STX44, Liconic; 30°C, ≥95% humidity, 500 rpm shaking), a pipetting unit (Lynx LM900, Dynamic Devices), a plate shaker (BioShake 3000elm, QInstruments), a plate reader (Synergy H1, BioTek), and a robotic arm (Acell, HighRes Biosolutions), scheduled with Cellario software (v3.4.0.2636).

### Extinction definition and detection limit

A luminescence detection threshold (LUM > 100) distinguished signal from background in evolution experiments. The threshold was set using the Tukey method applied to LUM_max_ values from control (empty) wells: the interquartile range (IQR) of the control LUM_max_ distribution was computed as the distance between the 25th (Q1) and 75th (Q3) percentiles (IQR = Q3 − Q1), and values exceeding the upper outer fence (Q3 + 3×IQR) were classified as outliers; the resulting threshold corresponds to approximately 10^3^ CFU/well. A population was scored extinct once its yield fell, and remained, below this threshold for all subsequent transfers; extinction time was the first such transfer day. To test whether extinctions within a phylogenetic group departed from the rate expected by chance, we used a simulated null model: for each treatment, 10,000 replicate extinction counts were simulated from a binomial distribution using the pooled extinction probability across all treatments, and one-sided *p*-values were calculated as the proportion of simulations with counts ≥ observed, adding +1 to both the numerator and denominator. *p*-values were Bonferroni-corrected for multiple comparisons.

### Fixed-drug schedule evolution experiment (extended)

Selection criteria of *Pseudomonas* isolates were: (i) resistance to NIT and CIP exceeding that of the focal strain, (ii) stability in co-cultures with *Elux* over extended periods of time, and (iii) different magnitudes of ecological interaction with *Elux*. Resistance of the isolates was assessed over two-fold dilution series and gradients covering 0.78–199.68 µg/mL NIT and 0.004–1.024 µg/mL CIP (Table S4). Growth yield was quantified as the maximum OD_600_. Strains were retained if their MIC exceeded 50 µg/mL NIT and 0.05 µg/mL CIP. To quantify ecological interactions and evaluate stable coexistence in co-culture in the absence of antibiotics, *Elux* was co-cultured with each *Pseudomonas* isolate as described above. Cultures were transferred every 24ah via pinning in a 10^−3^ dilution into fresh M9 medium for five days. RLU was measured every ∼30 minutes, and *Elux* yield was quantified as LUM_max_. Survival was measured as the number of replicates with LUM_max_ above the noise threshold after five days. Isolates with three surviving replicates were considered further. Of the 15 *Pseudomonas* isolates, nine met the criteria for resistance and stability in the absence of drugs (Table S4). We chose six isolates representing different magnitudes of ecological interaction to test stability in the presence of NIT or CIP. Co-culture experiments were repeated at sub-MIC concentrations for these six strains (4 µg/mL NIT or 0.002 µg/mL CIP). Four *Pseudomonas* strains (*P. lurida*, *P. corrugata*, *P. rhodesiae*, and *P. koreensis*) were selected based on their ability to support *Elux* survival for five days in the presence of the antibiotics.

### Mutation analysis (extended)

Breseq output was further examined for mutations not resolved by its automated predictions. Unassigned missing-coverage and new-junction evidence was inspected and annotated manually (Data S1). To detect gene amplifications, we identified contiguous genomic regions of at least 1,000abp with coverage at least twice the genome-wide median, or regions of at least 200abp with coverage at least three times the median. Amplifications were validated by visual inspection of aligned reads using the Integrative Genomics Viewer (IGV, v2.19.7). To identify potential horizontal gene transfer events, we first assessed the distribution of the fraction of sequencing reads mapped to the *Elux* reference genome across all samples from each sequencing run. Outliers in the distribution with fewer mapped reads, signaling potential presence of foreign genetic material, were detected using the Tukey method as samples with a mapped-read fraction below the lower inner fence, defined as Q1 − 1.5×IQR. For each outlier sample, unmapped reads were assembled *de novo* using SPAdes (Galaxy version 3.15.0, usegalaxy.org) with default parameters. Plasmids were annotated in contigs with the following criteria: (i) length ≥1,000abp, (ii) coverage ≥20×, and (iii) a BLAST (NCBI) match with ≥95% identity and ≥90% coverage to known plasmid sequences. Functional overview of genes within plasmid candidates was performed using Bakta^82^. Acquired antimicrobial resistance determinants were screened for with AMRFinderPlus^83^; none was detected on any contig. Both tools were run in Galaxy (usegalaxy.org) with default settings.

### Statistical analyses of mutations at the gene level

To identify potential shared mechanisms of adaptation, a gene was assigned to each mutation using a hierarchical rule set: variants were assigned to the affected open reading frame (ORF). If multiple ORFs were affected, the gene with the strongest functional relevance to antimicrobial resistance or stress response was selected based on literature or curated databases^57,84^. Intergenic variants were assigned to the gene with the nearest transcriptional start site, unless a stronger functional link applied. For structural variants (amplifications, deletions), the most frequently altered gene across samples was chosen, prioritizing known functional relevance among ties.

To test for gene overrepresentation, we used a one-sided binomial test under the null hypothesis of a uniform mutation distribution across genes. Analyses were performed separately for: (i) adaptation to the growth medium (all sequenced samples), (ii) adaptation to co-culture (all co-culture treatments, either pooled or by drug treatment), and (iii) adaptation to antibiotics (resistant clones from each drug treatment). To account for multiple testing, we controlled the false-discovery rate (FDR) by adjusting *p*-values using the Benjamini–Hochberg procedure. Genes were considered significantly enriched if their FDR-corrected *p*-value was less than 0.05. When a gene was significantly overrepresented in multiple treatments, the treatment with the lowest *p*-value was selected. Mutations observed in a sequenced ancestor clone from the fixed-drug schedule experiment were excluded (Data S1).

### Statistical analyses of fixed mutation counts

Mutation rates between treatment groups were compared using a two-sample Poisson rate test. The test was performed using the observed number of mutations and sample sizes in each group, with the null hypothesis of equal rates. The test statistic was computed as a chi-square statistic with one degree of freedom, and the corresponding *p*-value was used to assess significance.

## Supplementary figures, tables and data

**Figure S1.**
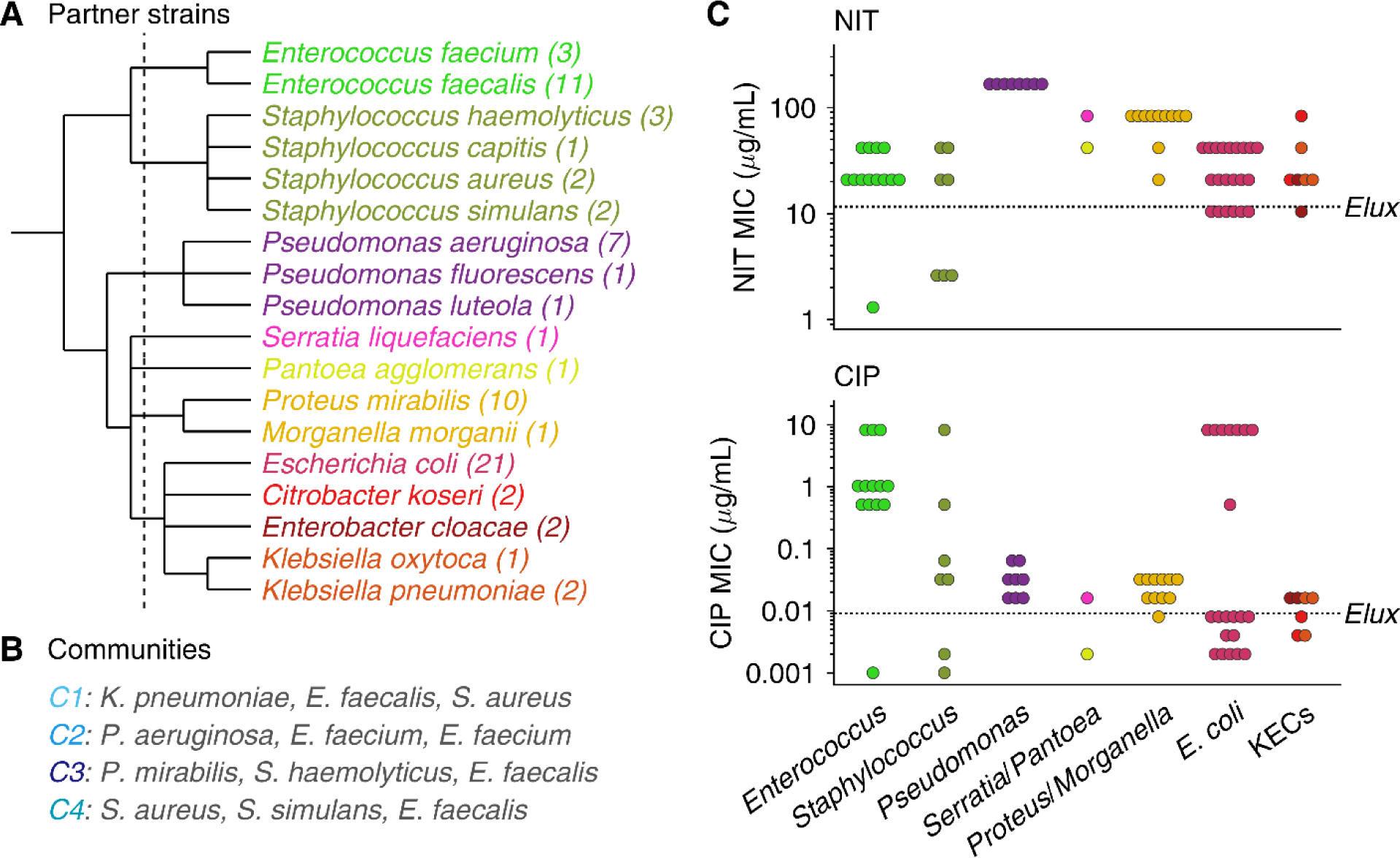
Phylogeny, community composition and antibiotic susceptibility of the urinary tract infection (UTI) partner isolates. **A)** Phylogeny of the partner species (PhyloT v2, NCBI taxonomy); numbers in parentheses are isolates per species (72 in total). The dotted line marks the cut defining the seven partner groups, which was adjusted in two ways. *E. coli* isolates were kept as a separate group because of their relatedness to the focal strain and high number, and the single *Serratia* and *Pantoea* isolates were combined into one group. Three isolates (one *E. faecalis*, one *P. aeruginosa* and one *S. capitis*) were excluded for contamination, leaving the 69 partners used throughout (Table S1). **B)** The three partners making up each quartet; every quartet also contains *Elux*. C2 contains two different *E. faecium* isolates (strain IDs in Table S1). **C)** MIC of each partner for nitrofurantoin (NIT, top) and ciprofloxacin (CIP, bottom), by group. One marker per isolate (*n* = 69); colors as in A. Dotted line, ancestral *Elux* MIC (11.57 µg/mL NIT, 0.0092 µg/mL CIP). Isolates that grew at the highest concentration tested (166 µg/mL NIT, 8.2 µg/mL CIP) are plotted there, so their MICs are lower bounds.

**Figure S2.**
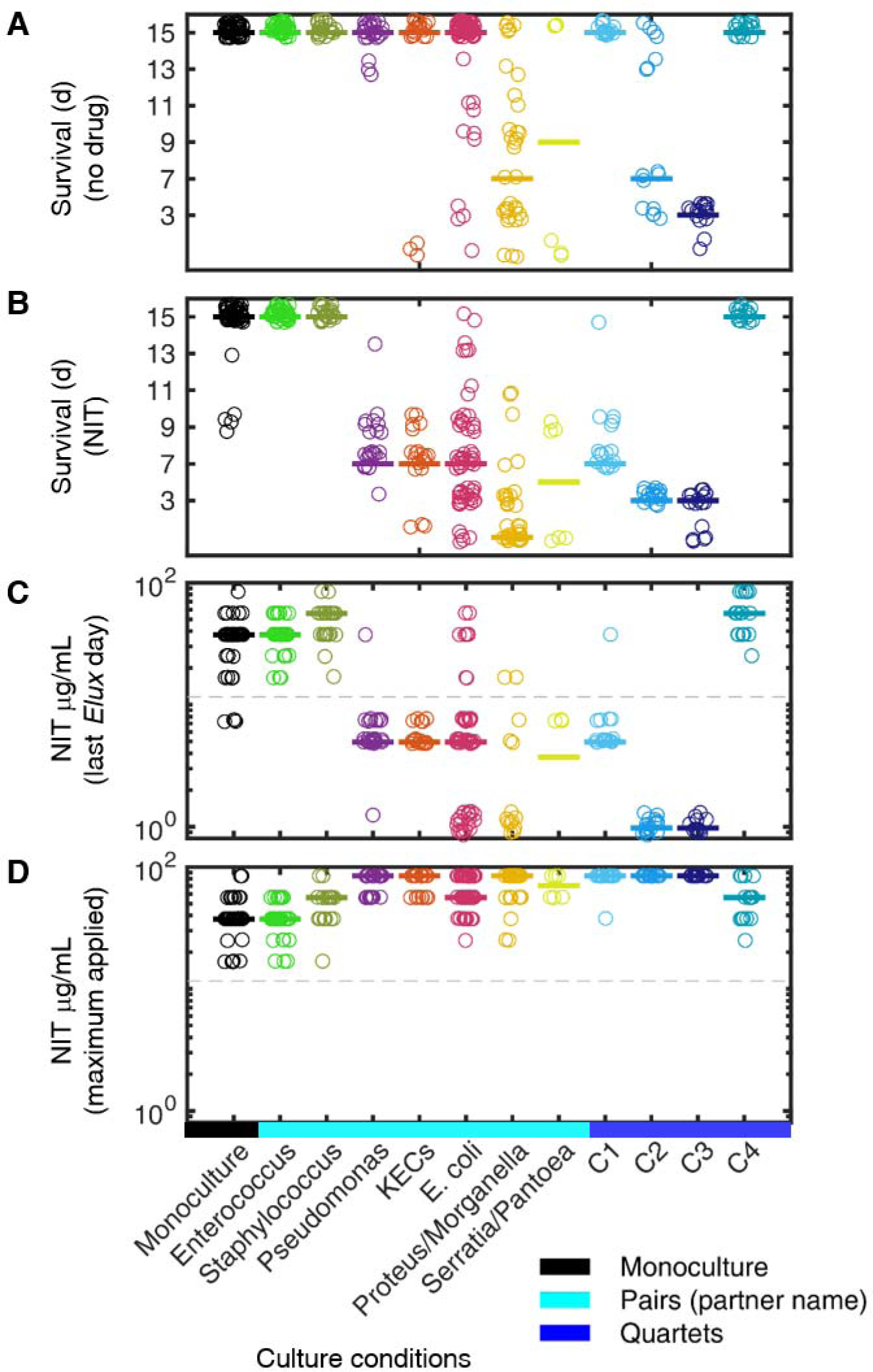
Frequent loss of the focal strain in co-culture under OD-feedback control. A, **B)** Survival time of *Elux* without drug (A) and under nitrofurantoin (B), taken as the last day on which its luminescence exceeded the detection threshold (Methods). Experiments ran for 15 days. **C)** NIT concentration applied on the last day *Elux* was detected. Populations that were lost went extinct near the ancestral MIC, whereas populations that survived had usually evolved resistance. **D)** Highest NIT concentration applied to each culture. Because this protocol set the dose from the total population size, the dose rose to high concentrations whenever the partner kept growing, through its own resistance or its adaptation to the drug. Each point is one culture. Pairs are grouped by partner phylogeny and quartets are the communities C1–C4, as indicated by the bar below the panels. Lines, group medians. In C and D, the dashed line is the ancestral *Elux* MIC (11.57 µg/mL).

**Figure S3.**
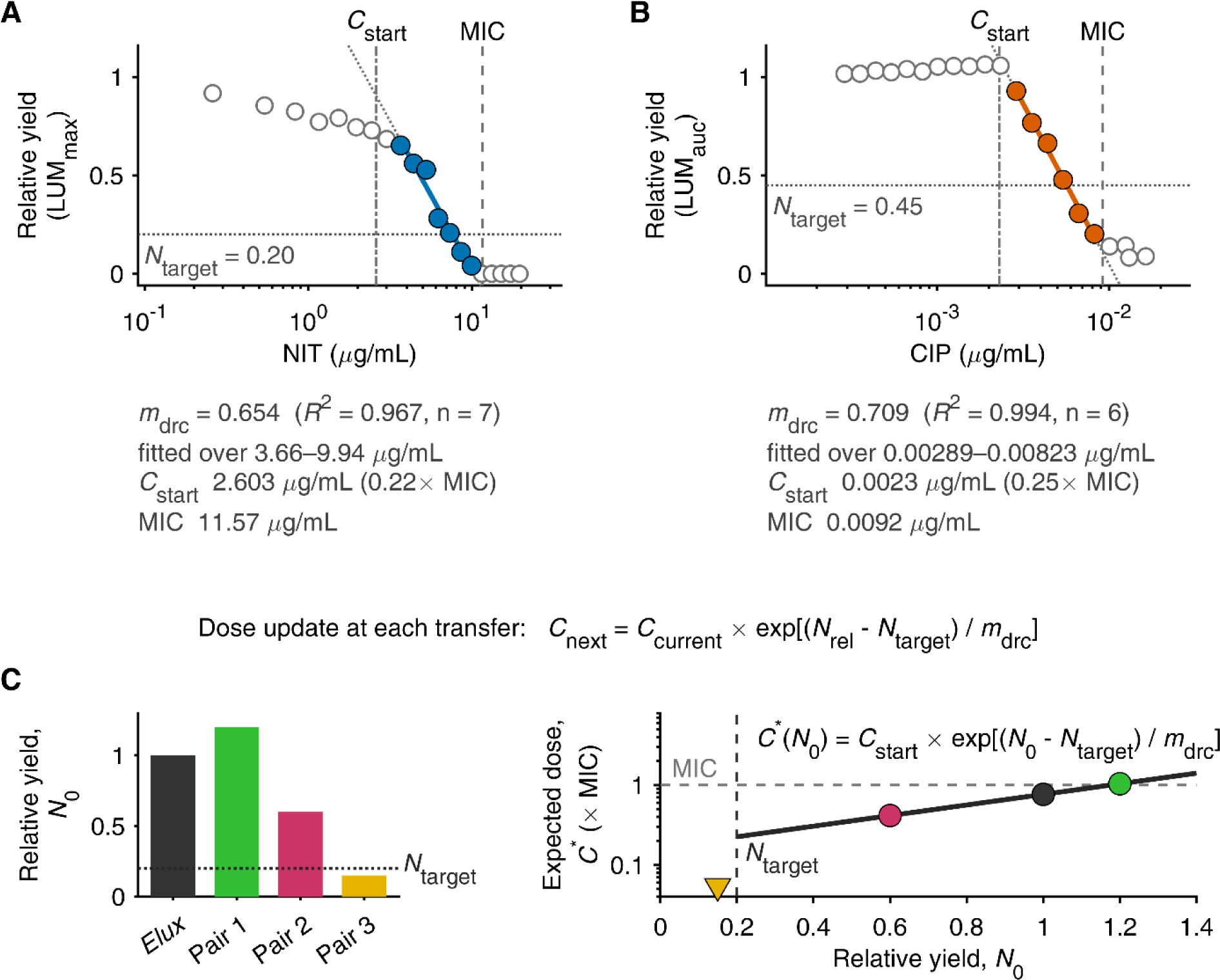
Dose-response curves and set points of the feedback control protocols. **A, B)** Dose-response curves of ancestral *Elux* in monoculture for nitrofurantoin (NIT, A) and ciprofloxacin (CIP, B), plotted as yield relative to the drug-free control against concentration on a logarithmic scale. Yield is maximum luminescence (LUM_max_) for NIT and area under the luminescence curve (LUM_auc_) for CIP, which gave smoother curves. Filled points mark the range used for the linear regression of relative yield on ln(concentration), and the gray dotted line extrapolates that fit. Its slope, *m*_drc_, enters the dose update shown between the panels, which moves the concentration according to the distance between the measured relative yield (*N*_rel_) and the target (*N*_target_, horizontal dotted line). Values below each panel give *m*_drc_ (with *R*² and *n*), the fitted range, *C*_start_ and the MIC. **C)** Schematic of how a partner’s effect on *Elux* yield shifts the expected dose. Left, relative yield N_0_ of *Elux* alone and with three hypothetical partners. Right, the model-based expected dose *C\**(*N*_0_) in the absence of evolution. The expected dose rises with N_0_, so it is higher than for *Elux* alone with a partner that raises *Elux* yield (green) and lower with one that lowers it (pink). Where a partner holds *Elux* below the set point (N_0_ ≤ *N_target_,* yellow), no dose can reach it, and the protocol lowers the concentration at every transfer until it reaches the lowest deliverable dose (triangle). Dashed horizontal line, MIC. The NIT parameters were used for this illustration.

**Figure S4.**
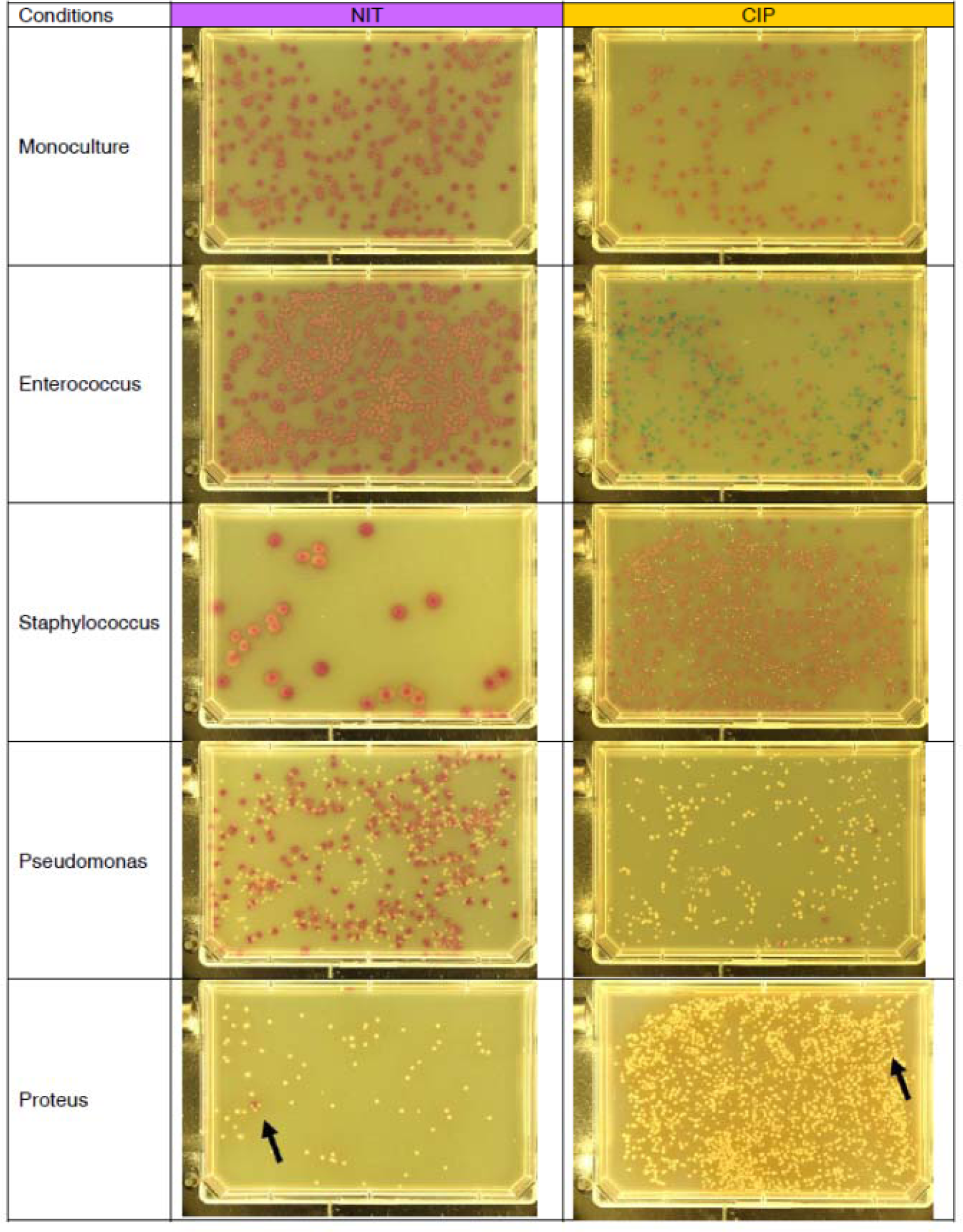
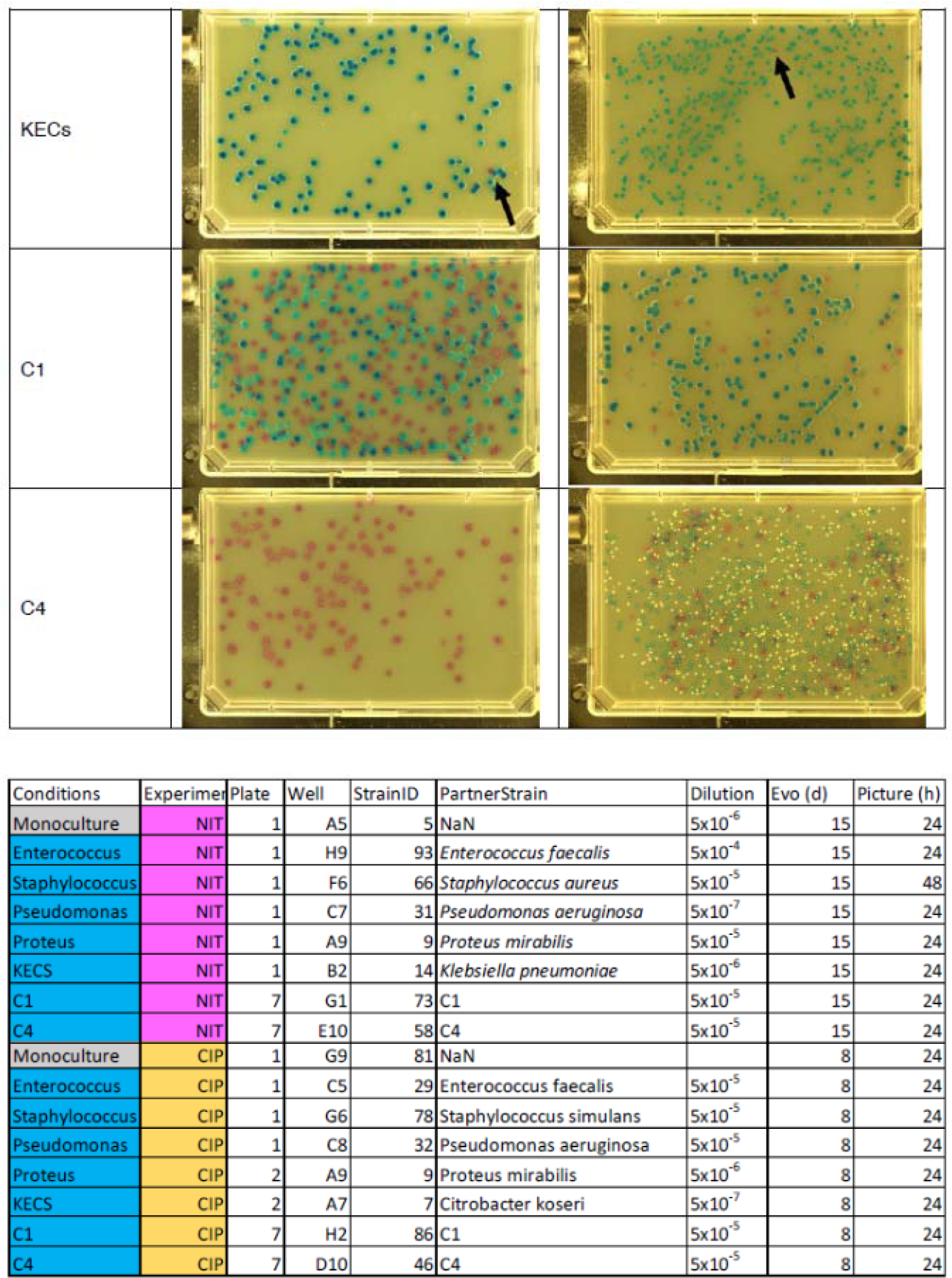
Coexistence of the focal and partner strains confirmed by plating. *Elux* was monitored by luminescence and its presence confirmed by plating on chromogenic agar. Representative agar plates from nitrofurantoin (NIT, left) and ciprofloxacin (CIP, right). Arrows mark *Elux* colonies where there are fewer than five. The table gives, for each plate, the well of origin, the partner strain, the plating dilution, the day of the experiment and the incubation time before imaging; dilutions differ between plates, so colony density is not comparable across panels. *Elux* and its partners coexisted in most conditions. The consistent exceptions were the NIT co-cultures with *Enterococcus* and *Staphylococcus and* the C4 community (*Elux* with *E. faecalis*, *S. simulans* and *S. aureus*), in which no partner colonies were recovered. Brightness and saturation were adjusted for visibility.

**Figure S5.**
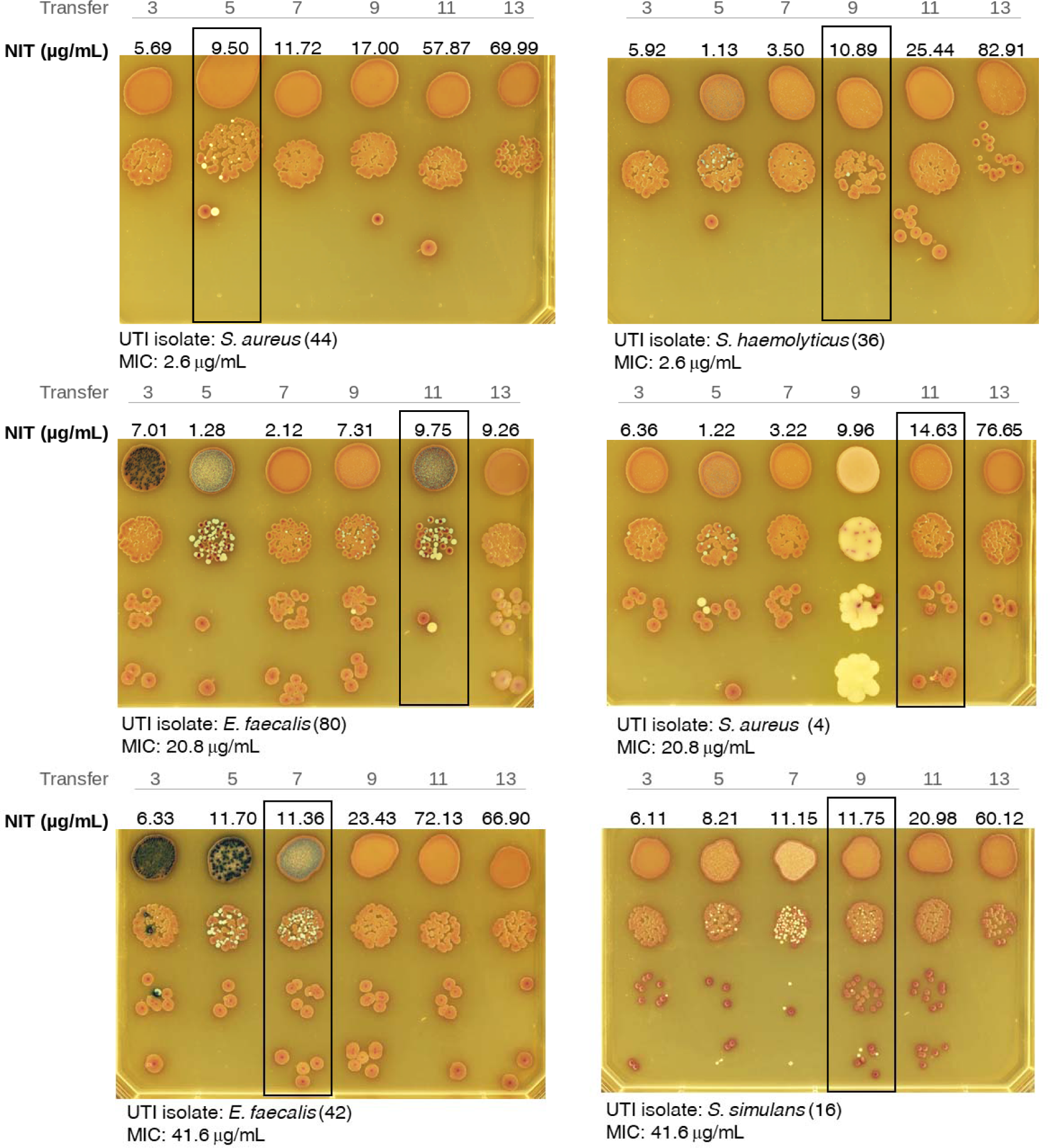
Loss of *Enterococcus* and *Staphylococcus* partners during nitrofurantoin selection. Colony growth after 48 h from 5 µL drops of four 100-fold serial dilutions (top to bottom, 5×10^−2^–5×10^−8^) of samples from transfers 3, 5, 7, 9, 11 and 13 (left to right). Above each panel, the transfer number and the nitrofurantoin concentration applied at that transfer (µg/mL). Below each panel, the partner isolate with its glycerol stock number and its own nitrofurantoin MIC. Pink colonies, *Elux*; white or blue colonies, the Gram-positive partner. The box marks the last transfer at which the partner was detected by plating.

**Figure S6.**
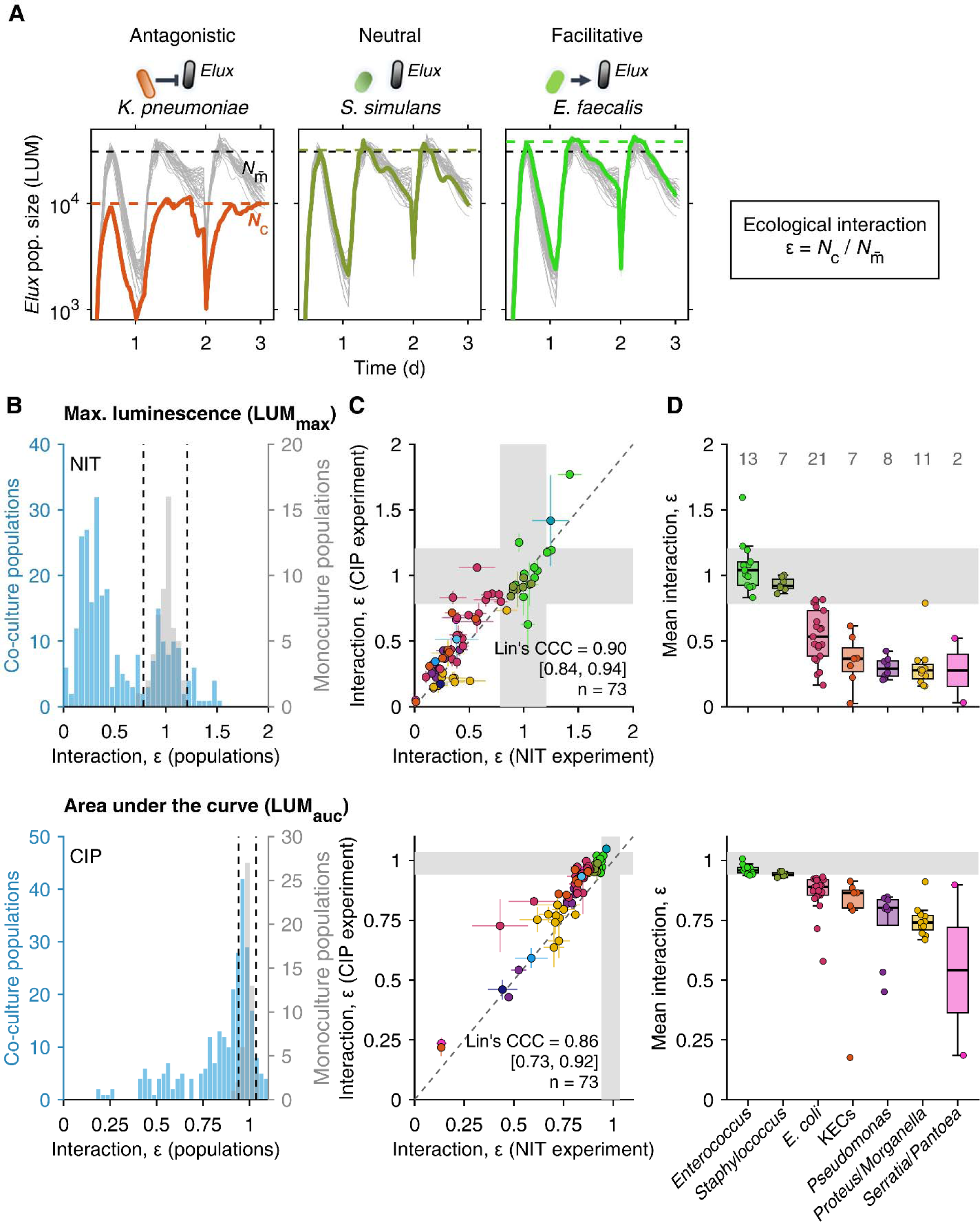
Quantification, reproducibility and phylogenetic distribution of the ecological interaction ε**. A)** ε is the ratio of *Elux* yield in co-culture (dashed colored line*N_c_*) to its median yield in monoculture (*N_m̅_*dashed black line) over the first three days, before any antibiotic was applied (Methods; equation and symbols at right). Colored curves are the co-culture time courses; gray curves are the individual monoculture replicates. The examples are an antagonistic partner (*K. pneumoniae*), a neutral one (*S. simulans*) and a facilitative one (*E. faecalis*). **B–D)** Top row, ε from maximum luminescence (LUM_max_); bottom row, ε from the area under the luminescence curve (LUM_auc_). The NIT and CIP experiments served as two biological replicates. Classification thresholds (dashed lines in B, gray bands in C and D) are the mean ± 2 SD of the *Elux* monocultures. **B)** Histograms of ε in monoculture (gray, right axis; *n* = 52) and co-culture (blue, left axis; *n* = 271), for the NIT experiment (top) and the CIP experiment (bottom). **C)** Mean ε per culture condition in the two biological replicates (*n* = 73; 69 pairs and 4 quartets), each averaged over its technical replicates (3 per pair, 16 per quartet); error bars, ±1 SD. Colors as in Fig. S1, quartets in blue. Dashed diagonal, 1:1 line. Agreement is given as Lin’s concordance correlation coefficient (CCC) with its 95% bootstrap confidence interval. **D)** Mean ε of the 69 partner isolates in pairs, averaged over both replicates and grouped by phylogeny. Each point is one isolate; numbers give the isolates per group. Boxes, median and interquartile range; whiskers, 1.5× the interquartile range. KECs, *Klebsiella* spp., *Enterobacter cloacae* and *Citrobacter koseri*.

**Figure S7.**
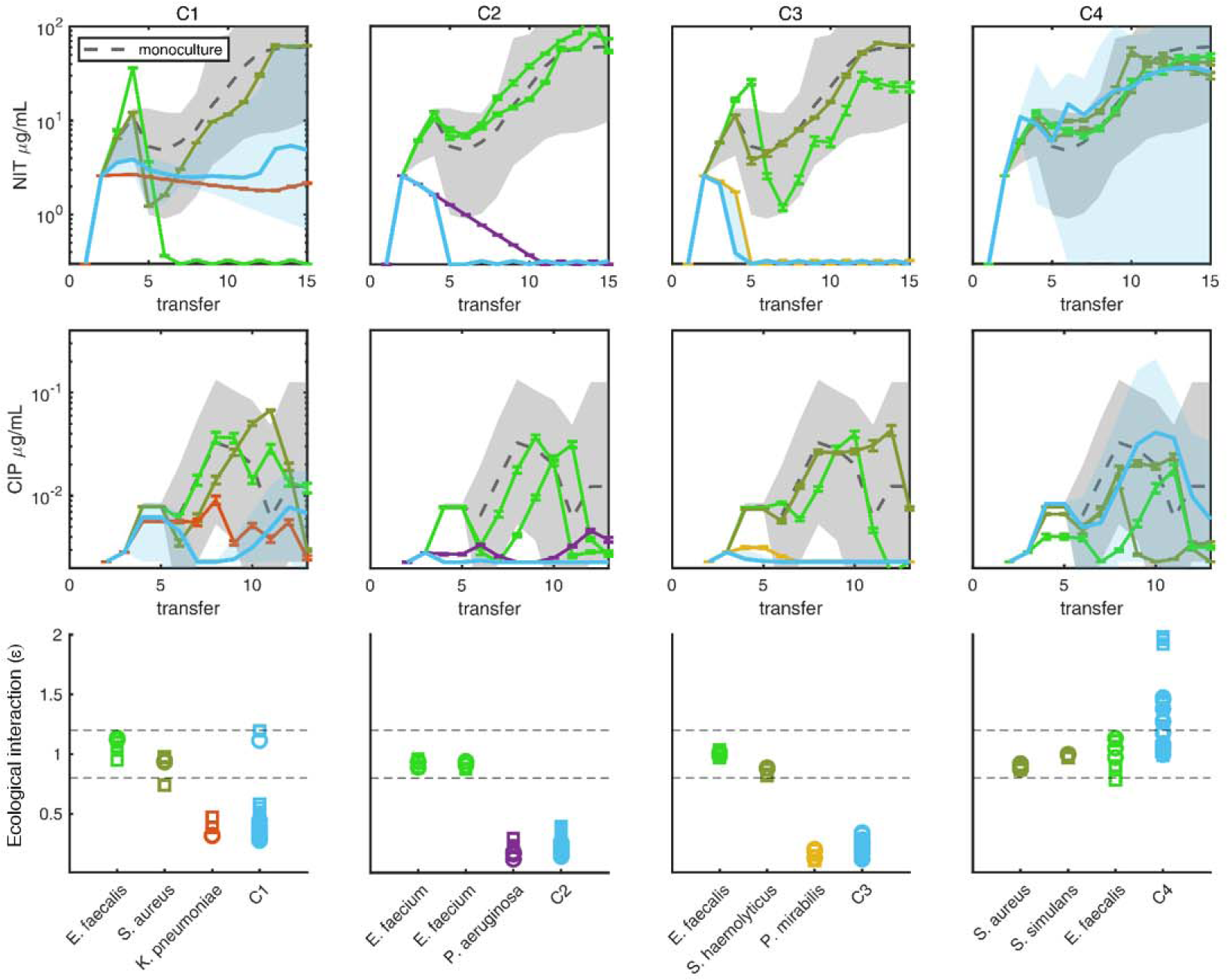
Resistance trajectories and ecological interactions in quartets and their constituent pairs. Columns, communities C1–C4. Top and middle rows, the nitrofurantoin (NIT) and ciprofloxacin (CIP) concentration applied over transfers to *Elux* in monoculture, in the quartet and in pairs with each of its three member isolates. Gray dashed line and gray shading, mean and min–max range of the surviving monoculture replicates; blue line and shading, the same for the quartet; colored lines, the pairs (mean of replicates, error bars ± standard error, colors as in Fig. S1). Bottom row, the ecological interaction ε of each pair and of the quartet; circles, NIT replicates; squares, CIP replicates. Dashed lines, the thresholds separating antagonistic (ε < 0.8), neutral (0.8 ≤ ε ≤ 1.2) and facilitative (ε > 1.2) interactions.

**Figure S8.**
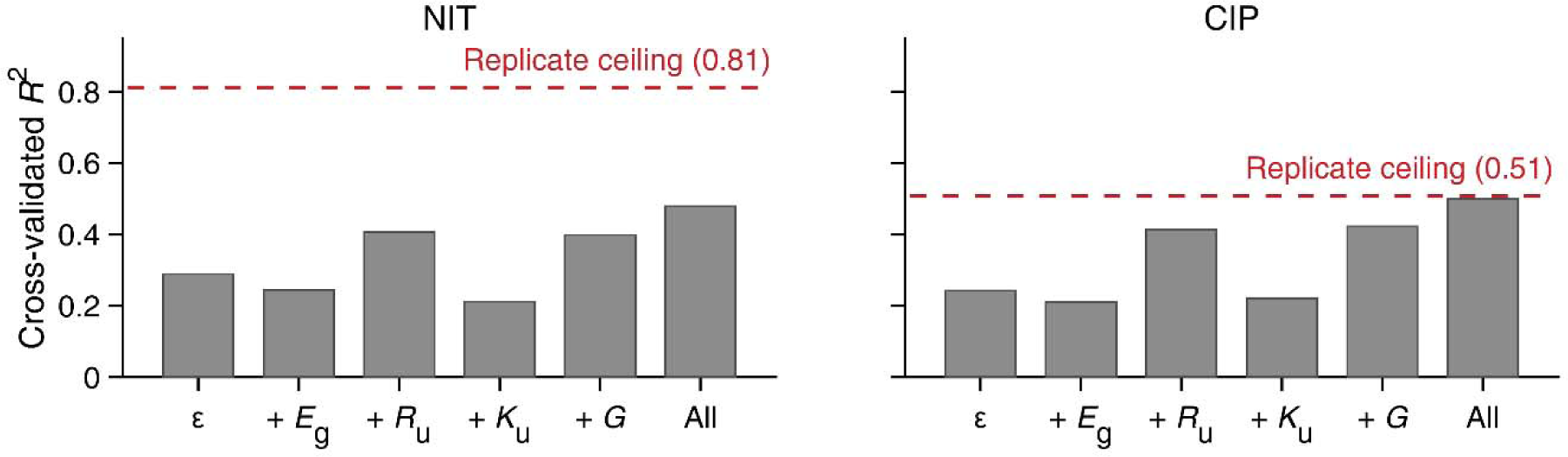
Partner resistance improves the prediction under both drugs when the phylogenetic group is left out of the base model. Leave-one-strain-out cross-validated *R*² of linear models of Δ*C*, as in Fig. 3C but with the phylogenetic group left out. NIT, left (n = 60 partner strains); CIP, right (n = 66). The base model contains the ecological interaction alone; bars add one factor at a time to that base, and “All” includes all four. The dashed line shows the replicate ceiling for that drug (0.81 for NIT, 0.51 for CIP).

**Figure S9.**
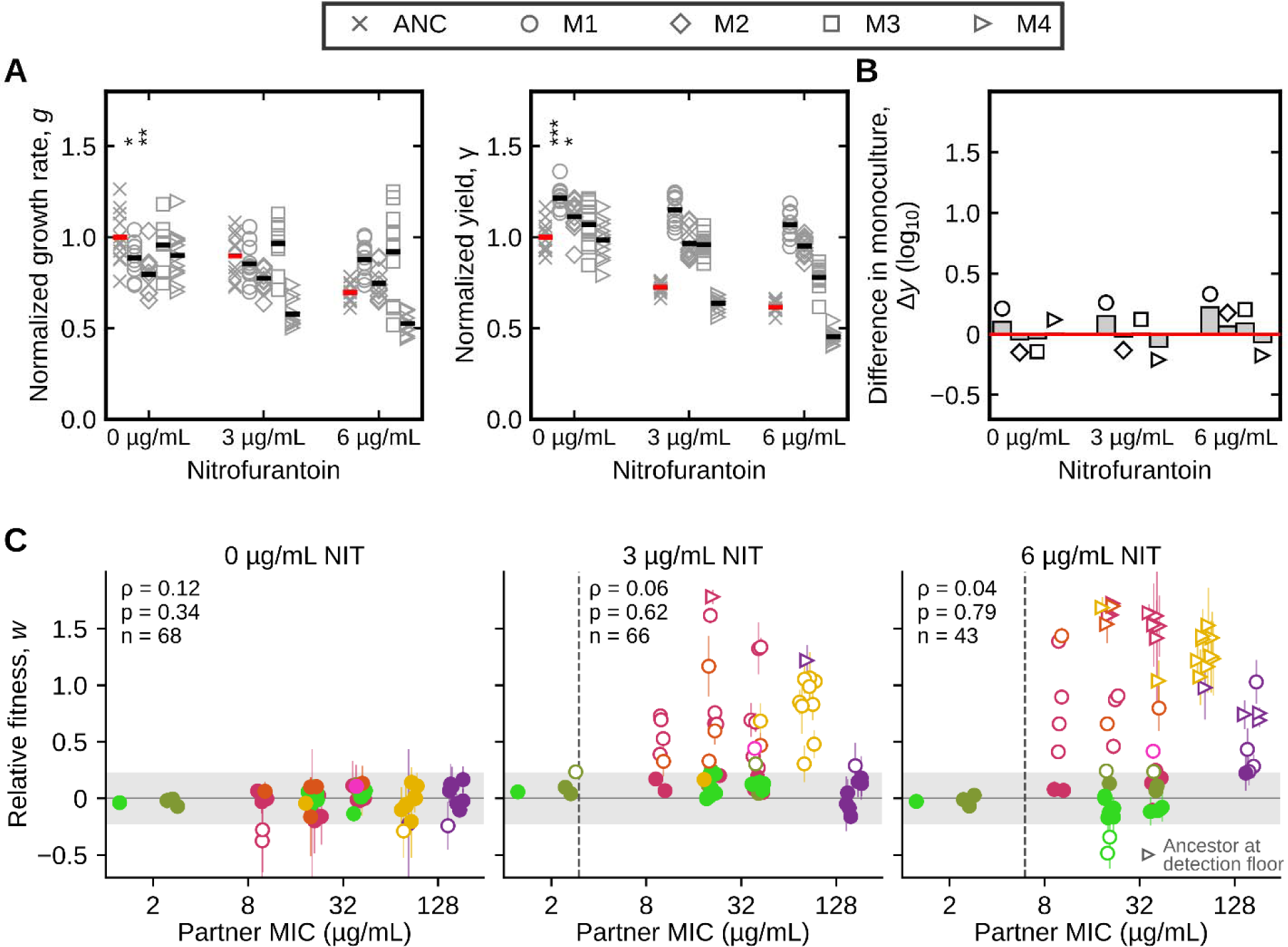
Fitness of the resistant mutants in monoculture and its lack of correlation with partner resistance. **A)** Growth rate (left) and yield (right) of *Elux*_anc_ (ANC) and mutants M1–M4 in the first transfer (7–11 replicates each), normalized to the mean of ANC with no drug. Lines: means. Stars: significant ANC–mutant differences without drug (Wilcoxon rank-sum, two-tailed; *: *p* < 0.05, **: *p* < 0.005, ***: *p* < 0.001). Without drug, the M1 and M2 mutants grew slightly slower than ANC, indicating limited fitness costs of resistance. With NIT, they generally grew faster than ANC, and their mostly higher yields became more pronounced. The exception was M4, whose growth rate and yield both decreased with NIT, consistent with its low resistance (less than two-fold that of ANC) and distinct set of mutated genes (Fig. 4A). **B)** The difference between genotypes in monoculture (Δ*y*) used to calculate relative fitness (*w*), estimated as the log_10_ ratio of the median yield of the mutant to that of ANC at the same NIT concentration (11 replicates each), using data from the third transfer. Values at 0, 3 and 6 µg/mL NIT, respectively: M1, 0.10, 0.15 and 0.22; M2, −0.04, −0.02 and 0.06; M3, −0.03, 0.01 and 0.09; M4, 0.01, −0.10 and −0.07. Red line: ANC (Δ*y* = 0). The y-axis limits are those of C. **C)** Relative fitness (*w*) of the four mutants at 0, 3 and 6 µg/mL NIT against the NIT MIC of each partner strain. Markers: partner strains, mean *w* of the four mutants. Whiskers: ±1 SD. Colors: partner group, as in Fig. 1. Partner MICs are shown on a log2 axis with slight horizontal jitter. Gray band: 0 ± 2 SD of the partner means at 0 µg/mL (±0.23); filled markers are within it and not distinguishable from *w* = 0. Dashed vertical lines: NIT concentration of each panel. Triangles: partners in which the ancestor was at the detection floor; their *w* is a lower bound, and they were excluded from the correlations (3 µg/mL: *n* = 66; 6 µg/mL: *n* = 43). Relative fitness was not correlated with partner MIC at any concentration.

**Figure S10.**
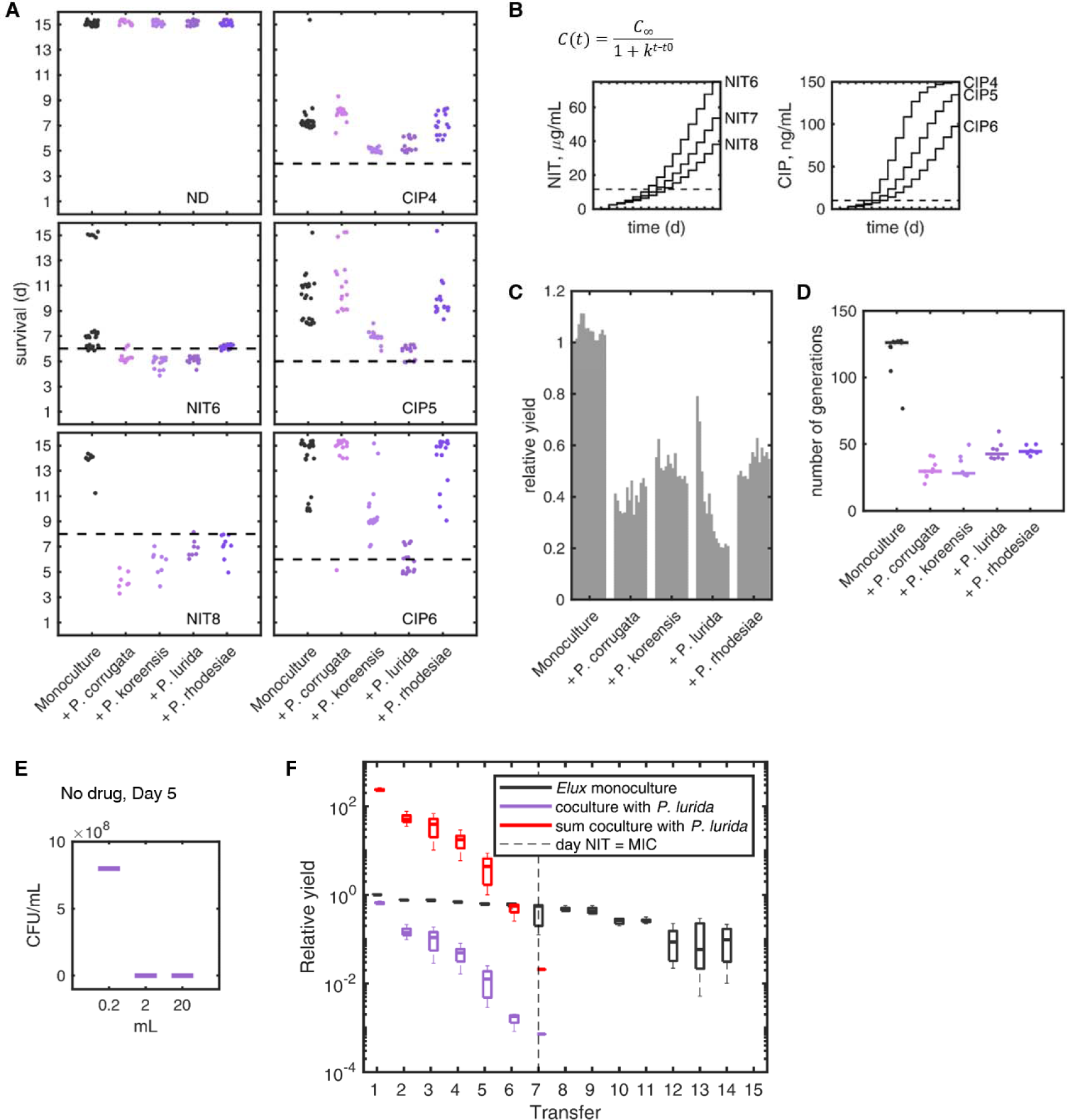
Fixed-drug schedule evolution of *Elux* alone and with *Pseudomonas* partners. **A)** Survival distributions for *Elux* in monoculture or co-culture with the four *Pseudomonas* isolates, across antibiotic concentration ramps (shown in B; ND, no drug). Partner-strain-specific evolution patterns appeared with ciprofloxacin (right column), resembling those seen in the feedback-controlled experiments (Fig. 2C,D). Dashed lines mark the days on which the *Elux*_anc_ MIC threshold was reached. The NIT7 results are shown in Fig. 5. **B)** Logistic drug-increase schedules for nitrofurantoin (NIT; left) and ciprofloxacin (CIP; right). The logistic formula for these schedules is shown, where *C*_∞_ denotes the maximum concentration approached as *t* → ∞, *k* describes the steepness of the curve, and *t*_0_ is the time at which the concentration is half-maximum. We chose *C*_∞_ as 10 or 15 times the MIC for NIT and CIP, respectively. The parameter *k* was set such that the MIC (dashed horizontal line) is reached after a fixed number of transfers, with *t*_0_ following from that condition. NIT: *C*_∞_ = 100 µg/mL, *k* ∈ [0.481, 0.783], *t*_0_ ∈ [7.0, 17.0]; CIP: *C*_∞_ = 150 ng/mL, *k* ∈ [0.487, 0.697], *t*_0_ ∈ [7.7, 13.3]. MIC was estimated as 10 µg/mL NIT and 10 ng/mL CIP in the M9 medium used in these experiments. **C)** Relative *Elux* yield over 15 days in mono- and co-culture without antibiotics; bars show the daily mean across replicates, normalized to the day-1 monoculture median. **D)** Estimated number of generations per replicate and culture condition in the NIT7 evolution experiment. The median of each population is shown with a horizontal line. **E)** *Elux* colony-forming units (CFU) per mL in co-culture with *P. lurida* without antibiotic at different culture volumes, after the fourth transfer. **F)** Relative *Elux* yield over 15 days in mono- and co-culture with *P. lurida* in the presence of NIT, normalized to the day-1 monoculture median. Panels C, D and F show data from an experiment with eight replicates in which luminescence was measured continuously; lines in box plots mark the median. The red box plots show the calculated relative yields as the sum of the co-culture replicates, estimated as the relative yields of co-culture replicates per transfer, scaled by the number of replicates surviving at each transfer (360 − *n*_1_, where 360 is the number of replicates and *n*_1_ is the number of cumulative extinct replicates at each transfer in the 360-replicate experiment). Dashed line marks the day on which the NIT concentration reached the *Elux*_anc_ MIC.

---

**Table S1. UTI partner strains used in this study.** The clinical isolates considered for the feedback-controlled evolution experiments and for the mutant relative-fitness experiment. Columns give the species name, the numeric identifier used throughout this manuscript (ID) and the original position in the plate array (Well). Strains belonging to a quartet are marked (Quartets, C1–C4), as are the strains removed from the analysis of each experiment. Each isolate can be traced to earlier work through its Glycerol number^25^ and Community^38^.

**Table S2. Test for excess extinction of the focal strain by culture condition.** For each evolution experiment and drug treatment (top row), we tested whether the observed number of *Elux* extinctions per culture condition departed from the rate expected under random extinction (one-sided test against a simulated binomial null, 10,000 simulations, Bonferroni-corrected).

Culture condition: *Elux* in monoculture, pairs (partner group) or quartets (community identifier). Total: populations per culture condition. Extinctions: cultures whose abundance stayed below the detection limit until the end of the experiment.

**Table S3. Relative fitness of nitrofurantoin-resistant mutants in co-culture, tested against the drug-free null.** Values underlying Fig. 4B for each of the 68 partners at 0, 3 and 6 µg/mL nitrofurantoin (NIT). Values are given for each of the four resistant mutants (M1–M4) and for their mean. Relative fitness *w* is measured against the ancestor in the same co-culture, so *w* = 0 indicates no fitness difference. For each value, *z* = *w*/SD, where SD is the standard deviation of *w* at 0 µg/mL NIT (0.187 for single mutants, 272 populations, i.e. 68 partners × 4 mutants; 0.114 for mutant means, 68 partners). *p*, two-sided *p*-value from the standard normal distribution; *q*, Benjamini–Hochberg adjusted *p*-value across the 68 partners, computed separately for each concentration and mutant. Values with |*z*| ≤ 2 were classified as showing no significant difference.

**Table S4. *Pseudomonas* isolates considered as partners for the fixed-drug schedule experiment.** The 15 isolates screened, with the data used to select among them. For each isolate: strain identifier; species assignment; source collection (origin and references in Methods); minimum inhibitory concentration of ciprofloxacin (CIP_MIC) and nitrofurantoin (NIT_MIC) in µg/mL; the ecological interaction with *Elux*, ε, as the mean and standard deviation across replicates (ε = *Elux* yield in co-culture relative to the median *Elux* monoculture yield in the absence of antibiotic); and the number of replicate co-cultures (out of three) in which the isolate itself survived three transfers in medium without antibiotic (ND), with 4 µg/mL nitrofurantoin (NIT) or with 0.002 µg/mL ciprofloxacin (CIP). An MIC of 200 µg/mL nitrofurantoin or 1 µg/mL ciprofloxacin indicates no loss of growth at the highest concentration tested, so the MIC is at or above that value. Antibiotic survival was assayed only for the isolates retained after the drug-free screen; NaN, not tested. Bold, the four strains used for the pilot evolution experiments, chosen for their resistance to the antibiotics, their stability in co-culture with *Elux* and the range of ecological interactions they span.

